# fSpecies delineation and cryptic diversity in the transatlantic mating compatible populations of the tiger sawgill mushroom, *Lentinus tigrinus*

**DOI:** 10.64898/2026.12.30.774001

**Authors:** Alexander J Bradshaw, Thomas Roehl, Sofie Irons, Humza Musharraf, Carlos Perez-Gazca, Isaac Perkis, Matthew Barrett, Terry W. Henkel, Todd F. Elliott, Marina Pires Corrêa-Santos, Nelson Menolli, Mubashar Raza, Javier F. Tabima, David S. Hibbett

## Abstract

Delineating species boundaries is a central challenge in biology and is particularly difficult in fungi, where morphological similarity and retained mating compatibility can obscure evolutionary independence. We present an integrative approach in the mushroom *Lentinus tigrinus* that combines phylogenomics, population genomics, morphology, and experimental hybridization with genomic verification of hybrid progeny to test whether retained mating compatibility reflects effective gene flow. *Lentinus tigrinus* sensu lato is a widespread Agaricomycete taxon that occurs across North America and Eurasia but was described based on European material. To assess intercontinental genetic coherence of *L. tigrinus* we constructed a phylogenomic framework with *L. tigrinus* and closely related taxa using 41 genomes, including 35 newly generated from fungarium specimens, and analyzed >400 ITS sequences, including sequences obtained from type specimens. Phylogenetic analyses recovered North American and Eurasian *L. tigrinus* as distinct sister lineages, while population genomic analyses revealed strong genetic differentiation and no evidence of contemporary gene flow. The lineages also differ morphologically; North American populations include both a sequestrate gastromycete-like “secotioid” form that is absent from Eurasian populations, as well the typical gilled “agaricoid” form, whereas Eurasian populations are agaricoid in form but possess an ephemeral partial veil. Although monokaryons from the two lineages remain mating compatible, progeny from intercontinental crosses grew slower than those from intracontinental crosses, suggesting postzygotic reproductive barriers. Together, these results show that i) mating compatibility alone can underestimate species boundaries in fungi, ii) measures of hybrid performance can help resolve conflicts between phylogenetic and mating evidence and also support recognition of the North American lineage of *L. tigrinus* as a distinct species.

## Introduction

Resolution of species limits is among the most difficult problems in biology (Darwin, 1856; Baum, 2009). In fungi, species boundaries have been evaluated using diverse criteria, including morphology, molecular phylogenies, and reproductive compatibility, but each of these approaches has limitations when applied independently. Morphological characters of fungal species are frequently cryptic (Lücking *et al*., 2020), morphologically variable (Salgado-Salazar *et al*., 2013; Alster *et al*., 2021), or convergent (Malagnac *et al*., 2008; Taylor & Ellison, 2010). Consequently, fungal diversity studies have increasingly relied on molecular approaches, particularly sequences from the internal transcribed spacer (ITS) region of the ribosomal RNA genes (Schoch *et al*., 2012). Although ITS is informative at the species level in many groups, standard sequence-similarity thresholds can both underestimate and overestimate species diversity (Nilsson *et al*., 2008; Hibbett *et al*., 2016). Heterotachy (variation in lineage-specific evolutionary rates) and intragenomic heterogeneity further complicate the use of ITS for recognizing fungal species, as demonstrated in groups including Cantharellales (Swenie & Matheny, 2023), *Fusarium* (O’Donnell *et al*., 1998), and *Lentinula* (Sierra-Patev *et al*., 2023).

To overcome the limitations of single-locus approaches, multilocus and genome-scale datasets have increasingly been used to delimit fungal species using phylogenetic concordance and multispecies coalescent frameworks (Taylor *et al*., 2000; Looney *et al*., 2020; Sierra-Patev *et al*., 2023; Bradshaw *et al*., 2024; Tremble *et al*., 2024; Carleton *et al*., 2026). Genome-scale data can resolve recently diverged lineages and quantify population differentiation and historical or contemporary gene flow. Nevertheless, phylogenetic and coalescent approaches have their own limitations. Strict applications of genealogical concordance may be complicated by incomplete lineage sorting and hybridization, whereas coalescent methods may conflate population structure with species boundaries (Sukumaran & Knowles, 2017a). Moreover, phylogenetic divergence alone does not necessarily indicate the extent to which reproductive barriers have evolved between lineages. Integrating genomic evidence of evolutionary independence with direct tests of reproductive compatibility can provide a more complete assessment of species boundaries.

In this study, we treat species as separately evolving metapopulation lineages under an integrative, unified species concept (De Queiroz, 2007), in which phylogenetic distinctiveness, genetic differentiation, morphological diagnosability, and reproductive isolation are regarded as independent lines of evidence for lineage separation rather than as defining criteria (Dayrat, 2005; De Queiroz, 2007). Under this framework, reproductive isolation, the defining criterion of the biological species concept (Mayr, 1942), is evaluated as one of several independent lines of evidence, and retained mating compatibility does not by itself preclude recognition of separate species.

Mating compatibility has been widely used in studies of saprotrophic Agaricomycetes (Petersen, 1995). Conventional mating assays test only whether monokaryotic isolates can form dikaryotic mycelia. Successful pairings are commonly identified by the formation of clamp connections, diagnostic anatomical structures that facilitate the partitioning of nuclei into daughter cells during mitosis in dikaryons of Basidiomycota (Casselton & Olesnicky, 1998). Dikaryon formation, however, is only an early stage of sexual reproduction. Genetically divergent individuals may remain capable of plasmogamy and dikaryon formation while exhibiting reduced dikaryotic growth, failure to produce fruiting bodies, impaired meiosis, reduced basidiospore viability, or reduced fitness or fertility of their progeny (Lu *et al*., 2024). The ability to form clamp connections may therefore persist after the evolution of other reproductive barriers, potentially causing conventional mating assays to overestimate the capacity for effective gene flow between divergent populations (Anderson & Ullrich, 1979; Petersen & Bermudes, 1992; Petersen *et al*., 1999). Experimental crosses carried through fruiting and meiosis can reveal such barriers, because the growth and fruiting of dikaryons and the viability and performance of their meiotic progeny can be compared directly between intra- and inter-lineage crosses (Dettman et al., 2003; Giraud et al., 2008).

The wood-decaying mushroom *Lentinus tigrinus* (Bull.) Fr., commonly known as the “tiger sawgill,” provides an opportunity to evaluate the relationship between phylogenetic divergence and reproductive compatibility in fungi. In his monograph of *Lentinus*, Pegler (1983) classified *L. tigrinus* in section *Tigrini* along with five other species (Supplementary Discussion S1). According to Pegler (1983), *L. tigrinus* occurs primarily in Europe, Eurasia, and North America, although he also cited specimens from Africa, including Ghana, Nigeria, and Sudan (Supplementary Table 1). *Lentinus tigrinus* is typified by an illustration (an “iconotype”) of *Agaricus tigrinus* by Bulliard (1781) in his *Herbier de la France* (Figure 1A), and the name must therefore be applied to European material. North American collections have been described under several names, including *L. schweinitzii* Fr. (1825), *L. ravenelii* Berk. & M.A. Curtis (1849) (Figure 1B), and *Lentodium squamulosum* Morgan (1895) (Figure 1C). Pegler (1983) considered these names, along with thirteen others, to be synonyms of *Lentinus tigrinus*.

**FIGURE 1:**
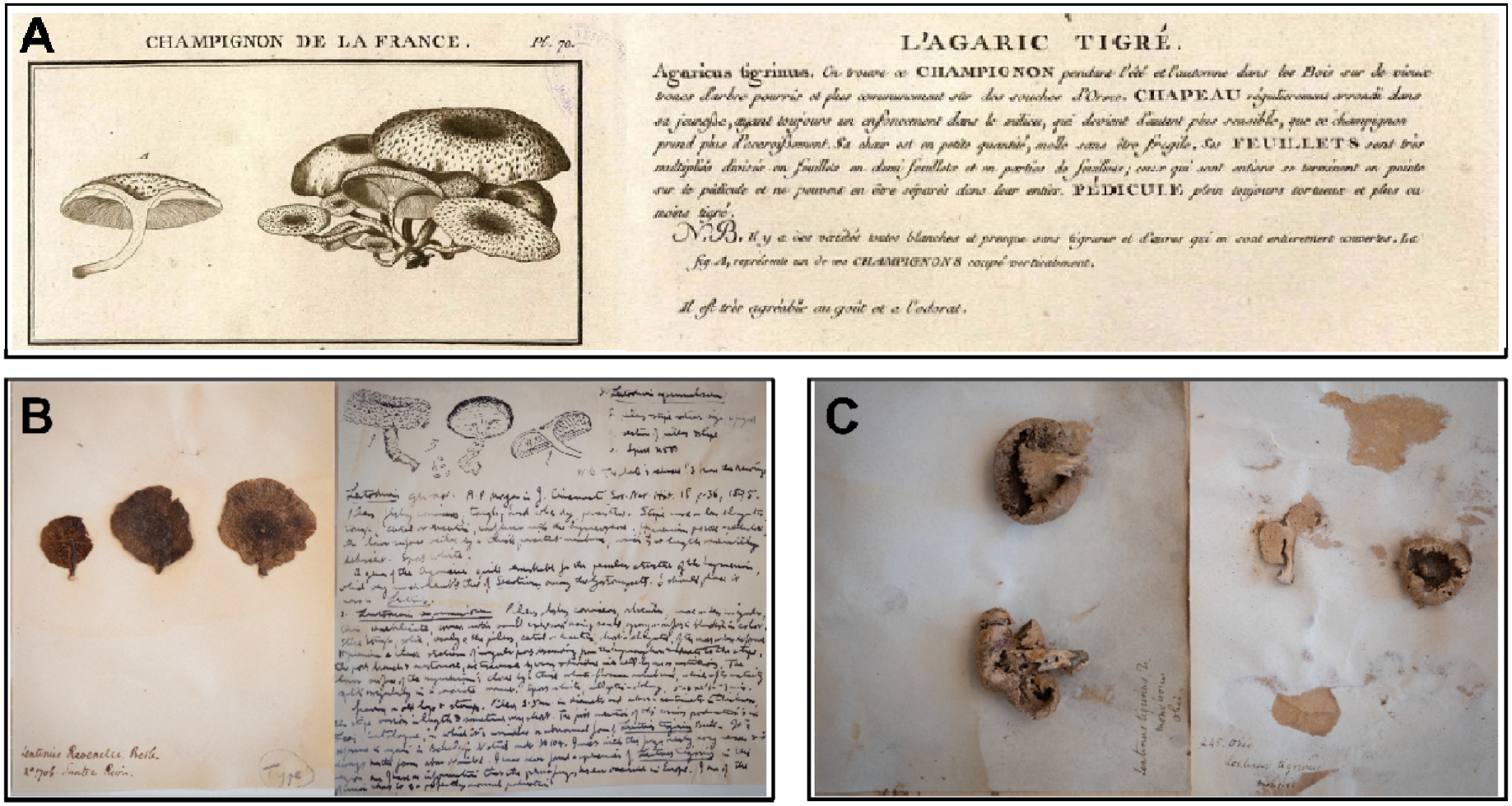
Historical type specimen vouchers and descriptions of *Lentinus* species. (A) Iconoype illustration of and written description and type specimens of *L. tigrinus*, which has no physical type specimen (Bulliard, 1781). (B) Voucher specimen and written notes of *Lentinus ravenelii* (K-M000955583), (C) Voucher specimen of *Lentodium squamulosum* (=*Lentinus squamulosuous*, K-M000984817), no written notes were included with the original specimen deposition.

Two morphological features distinguish North American and Eurasian populations currently classified as *L. tigrinus*. First, North American populations exhibit a striking fruiting body polymorphism, including an “agaricoid” form with exposed lamellae and a “secotioid” form in which the spore-producing structures are enclosed by a persistent layer of tissue. The secotioid form has not been observed in Eurasia, where all known specimens are agaricoid. and secotioid forms from North America are mating compatible and have been considered conspecific (Rosinski & Robinson, 1968; Hibbett et al.1994). The secotioid phenotype exhibits simple Mendelian inheritance as a recessive trait and has served as a model for studies of mushroom development (Hibbett et al. 1994; Wu et al. 2018).

A second morphological difference is the presence of an ephemeral partial veil in basidiomata of European *L. tigrinus*. The veil extends from the stipe apex to the pileus margin in young fruiting bodies and leaves a faint annulus on the stipe (Pegler, 1983, p. 45). Even with careful morphological examination such a vein has not been observed in North American individuals (Hibbett *et al*., 1994). Importantly, the partial veil of European specimens is developmentally distinct from the persistent tissue enclosing the hymenophore of North American secotioid specimens. In the latter, sequestration results from a proliferation of hyphae emerging from the margins of developing lamellae (Hibbett *et al*., 1994). Thus, the European partial veil and the tissue enclosing the North American secotioid form are not homologous.

Molecular evidence has also suggested that the North American and Eurasian populations of *L. tigrinus* may represent independently evolving lineages. Grand et al. (2011) analyzed ITS sequences across *Lentinus*, with particular emphasis on sect. *Tigrini*, and recovered two strongly supported sister lineages of *L. tigrinus* corresponding to Eurasia and North America. However, Grand et al. (2011) also found that monokaryons derived from North American and Eurasian collections could form dikaryotic mycelia in culture, as evidenced by the production of clamp connections. They therefore declined to recognize the two lineages as separate species, despite noting a “clear phylogeographic signal” and evidence of “long-term intercontinental separation” (Grand *et al*., 2011). The results of Grand et al. (2011) suggest that North American and Eurasian populations of *L. tigrinus* are genetically differentiated lineages that retain at least the initial stages of mating compatibility. Whether this compatibility extends to successful fruiting, meiosis, and production of viable progeny has not been tested.

Here, we report results of an integrative study to address species limits in *L. tigrinus*. We combined phylogenomics, population genomics, morphological analysis, mating tests, and post-zygotic measures of reproductive compatibility to test whether North American and Eurasian populations currently classified as *L. tigrinus* represent independently evolving species and whether they have potential for gene flow. To place *L. tigrinus* in its phylogenetic context, and to assess misidentifications, we sampled genomes across *Lentinus* sect. *Tigrini*, as well as over 400 ITS sequences from the entire genus. We obtained molecular data from cultures, collections donated by community scientists, and fungarium materials, including type specimens up to 177 years old.

## Materials and Methods

### Sources of material and publicly available genomes

Genomes and ITS barcode sequences were generated from 39 specimens, including 14 that were collected for this study and 25 that were received from fungaria (Supplementary Table 2). Fresh collections were made in Massachusetts, USA, and Region 8, Guyana (Supplementary Methods S1).

Fungarium specimens emphasized *Lentinus* sect. *Tigrini*. Based on label identifications, the fungarium materials comprised 19 specimens representing sect. *Tigrini*, including *L. tigrinus* (2 specimens from North America and 10 specimens from Europe), *L. concinnus* (4 specimens), *L. glabratus* (1 specimen), *L. punjabensis* (1 specimen), and *L. retinervis* (1 specimen), and two specimens from sect. *Rigidi* (*L. sajor-caj*u, and *L. cladopus*). Samples of the *L. sclerogenus* holotype were also sampled but did not yield sequence data. We also sampled four fungarium specimens of *Polyporus tricholoma*, which was used as an outgroup. Loans and permits are described in Supplementary Methods S1. Geographic origins, year of collection, type status and all other pertinent voucher metadata of specimens are listed in Supplementary Table 2.

Six previously published genomes were used, including two *L. tigrinus* genomes (Lenti6 and Lenti7) from North American material (Wu *et al*., 2018), two genomes deposited as *P. brumalis* (Miyauchi *et al*., 2018; Tomé *et al*., 2022), one genome deposited as *P. arcularius* (Varga *et al*., 2019), and one genome deposited as *P. squamosus. Polyporus brumalis* and *P. arcularius* have been classified as *L. brumalis* and *L. arcularius*, respectively (Zmitrovich, 2010); both are placed in *Lentinus* subgen. *Polyporellus*, outside sect. *Tigrini* of subgen. *Lentinus* (Zmitrovich & Kovalenko, 2016). Based on the genus-wide ITS analysis (see below), the “*P. squamosus*” genome appears to be misidentified and is likely *L. substrictus*, a poroid species that was formerly classified as *P. ciliatus* (Zmitrovich & Kovalenko, 2016) or a closely related species. Hereafter, we refer to these taxa as *L. brumalis, L. arcularius*, and *L. substrictus*.

### Culturing of Fresh Specimens

Cultures were isolated from fresh fruiting bodies on malt-yeast extract agar (MYA) and grown in liquid culture for DNA extraction (Supplementary Methods S1). Spores were collected in sterilized reverse osmosis water from spore prints or fresh hymenophore tissue, and single spore isolates (SSIs) were produced by plating a dilution series (1:10, 1:100, 1:1000) of the spore suspension onto an MYA plate. Isolated colonies were subcultured and confirmed to be monokaryotic by the absence of clamp connections.

### DNA Extraction, Library Preparation, and Genome Sequencing

DNA extraction and sequencing was performed following Bradshaw *et al*. (2024). Briefly, tissue was bead-homogenized, digested in SDS buffer with proteinase K, and extracted twice with phenol:chloroform (Supplementary Methods S2). Old fungarium type specimen sequencing followed the same extraction method, but an altered library preparation in-house using the NEBNext UltraShear® FFPE DNA Library Prep Kit (NEB cat. no. E6655), while skipping the fragment shearing step, which allows for better sequencing of old fungarium material (Bradshaw, 2022; Varga *et al*., 2025). Type specimens were sequenced at an increased depth of 6GB/per sample to account for lower library complexity and the presence of endogenus DNA. Less fragmented gDNAs were prepared with the NEBNext® Ultra™ II DNA Library Prep Kit for Illumina® (NEB cat. no. E7645). All libraries were sequenced on an Illumina® NovaSeq 6000 with PE 2 × 150 bp chemistry at Novogene Corp., Sacramento CA.

### Genome Assembly and Quality Control

Raw sequencing read quality control was performed using FastQC v0.12.1 and MultiQC v1.14 (Ewels *et al*., 2016), followed by quality filtering and trimming with FASTP v0.23.4 (Chen *et al*., 2018). After trimming, two assembly methods were performed. The first used the Metagenomic assembler MegaHit v1.2.9 (Li *et al*., 2015) under default settings. The second was performed using SPAdes v3.15.2 (Bankevich *et al*., 2012; Prjibelski *et al*., 2020). Genome completeness was then measured and compared using Benchmarking Universal Single-Copy Orthologs (BUSCO) v6.0 (Simão *et al*., 2015) with the AUGUSTUS (Stanke *et al*., 2006) gene prediction pipeline using the “phanerochaete_chrysosporium” species training set and the polyporales_odb12 reference database. The assembly that produced the highest Complete BUSCO score for each sample was used for phylogenomic reconstruction. BUSCO scores and assembly statistics are reported in Supplementary Table 3. Assembly settings are given in Supplementary Methods S3.

### Type Specimen Genomes and Extraction of Barcode Loci

Genomes from type specimens were assembled using SPAdes v3.15.2 with kmer lengths every 2 values between 21 and 127, inclusive, which is beneficial for assembling highly fragmented genomes (Bradshaw *et al*., 2024). To assign taxonomy to contigs within each assembly, blastn 2.10.1 (Morgulis *et al*., 2008) was used with an e-value of e-10 to create a hits file, which was then passed to BlobToolKit v4.4.5 (Challis *et al*., 2020), which assigned total taxonomic ranks to each genome contig. Contaminant contigs were removed and the genomes reassembled (Supplementary Methods S3). The ITS barcode loci were extracted using PathRacer (Shlemov & Korobeynikov, 2019) and Exonerate version 2.4.0 (Guy St.C., 2000) in conjunction with HMM profiles derived from previous studies (Bradshaw *et al*., 2024).

### Phylogenomic Analyses

Phylogenomic analyses were performed using complete single-copy BUSCO genes extracted from each assembled genome using the polyporales_odb12 standard database (supplementary data). Multiple sequence alignment (MSA) of each BUSCO gene was performed using MAFFT v7.525 (Katoh, 2002-7-15). MSAs were filtered using the “align filter” function of SEGUL 0.22.1 (Handika & Esselstyn, 2024). Filtering of BUSCO genes was performed using multiple minimal taxon percentage (--npercent) to attain matrix completion of each gene using an 85% complete threshold. Individual gene trees were created using IQ-TREE v3.0.1 (Wong *et al*., 2025-4-7) using ModelFinder (-m MFP) (Kalyaanamoorthy *et al*., 2017) and 1,000 ultrafast bootstrap (-bb 1000) replicates optimized using the --bnni flag (Hoang *et al*., 2018). Gene trees were concatenated and used for summary coalescent analysis with the Accurate Species Tree EstimatoR (ASTER*) v1.19 (Zhang *et al*., 2025), using the Weighted-hybrid algorithm. Branch lengths for summary coalescent species trees were estimated using IQ-TREE with the concatenated and partitioned file generated for the 85% filtered MSA. Full settings are given in Supplementary Methods S4.

### Backbone-Constrained ITS Phylogenetic Analysis and Genus-Wide ITS phylogeny

The type specimens of *L. squamulosum* (K-M000984817), *L. ravenelii* (K-M000955583), *L. sajor-caju* (Fr.) Fr. (1838) (K-M000955945), and *L. cladopus* Lév. (1844) (K-M000955886) yielded highly fragmented assemblies with low BUSCO scores (Supplementary Table 3), as such only ITS sequences were extracted from the assemblies for use in downstream phylogenetic analysis. To place them within the context our phylogenomic data, a phylogenetic analysis of ITS sequences from the lower quality type specimens and all the genome-sequenced materials was conducted. The phylogenomic tree, including predicted branch lengths, was use as a backbone monophyly constraint (Supplementary Figure 1) with IQ-Tree v3.0.1 and the same analytical method as above.

To expand geographic sampling of *L. tigrinus* and to place it in the context of the entire genus, a comprehensive data set of 681 ITS sequences of *Lentinus* was created (n = 636 from public, n=45 from this study). Representatives of poroid species that have been transferred into *Lentinus* (*L. arcularius, L. brumalis*, and *L. substrictus*) were also included, and five sequences of *P. tricholoma* were used for rooting purposes based on results of a previous phylogenetic analysis (Seelan *et al*., 2015). ITS sequences were aligned and trimmed to the 5’ (GAT<-/CATTA) and 3’ (GACCT/->CAAA) conserved ITS pattern (Dentinger *et al*., 2011-9-22). Sequences were removed if they were highly truncated (more than 100 bp from either conserved region), resulting in 487 (n= 442 from public, n=45 from this study) sequences for analysis. A maximum likelihood tree was constructed using IQ-TREE v2.4.0 (Minh et al., 2020) in the same manner as above (Supplementary Figure 2). Inter- and intraspecific ITS sequence variation between “*Lentinus tigrinus*” Clade A and Clade B was estimated using the dist.dna function with the raw model implemented in ape v. 5.8-1 (Paradis & Schliep, 2019).

### Reference Genome Hybrid Assembly and Quality Assessment

We refined and improved the reference assembly of the publicly available genome Lenti7 (GCA_003813185.1). Oxford Nanopore MinION long reads were generated from high-molecular-weight gDNA of the Lenti7 strain (Supplementary Methods S5). Cleaned and quality-filtered long reads, along with Illumina reads, were used for hybrid assembly using MaSuRCA version v4.1.4 (Zimin *et al*., 2017), with default settings.

Quality assessment was performed using the PAQman v1.2.0 (O’Donnell *et al*., 2025) pipeline, which leverages multiple commonly used, well-established bioinformatics tools to comprehensively assess genome assemblies. All assembly statistics can be found in Supplementary Table 4 and the full PAQman output is provided in Supplementary Data.

### Determination of Single Nucleotide Polymorphisms Variants

Genomic variants for the population dataset were derived from quality-processed short reads using the Genome Analysis Toolkit (GATK) v4.6.2.0 (Auwera & O’Connor, 2020). Reads were mapped to the Lenti7 hybrid reference, and haplotypes were called per sample and jointly genotyped (Supplementary Methods S6). The joint genotype VCF file was filtered using BCFtools v1.19 (Danecek *et al*., 2021) to include only biallelic SNPs (-m2 -M2). Minor allele frequency (MAF) was calculated using the +fill-tags plugin, and low-frequency variants were removed (MAF ≤ 0.05). Genotypes with read depth <10 were set to be missing, and loci with mapping quality <50 were excluded. Finally, the quality-filtered VCF file was then filtered to include only biallelic SNPs with no missing data, resulting in a high-confidence SNP dataset used for population genomic analyses.

### Population Structure Analysis

Population structure was assessed with maximum-likelihood clustering using ADMIXTUR (Zhou *et al*., 2011) which was run on the SNP dataset with cross-validation enabled (--cv) across *K*=2–4 ancestral populations. Model support was evaluated using cross-validation (CV) error, and the *K* value with the lowest CV error was considered the best-supported clustering solution (in this dataset, *K*=2).

Population genetic analyses were performed in R using adegenet v2.1.11 (Jombart & Ahmed, 2011). Genetic diversity among predefined populations was quantified using adegenet as above; individuals were assigned to populations based on sampling locality, and pairwise FST values were computed with the function gl.fst.pop, of the dartR v2.9.9.5 R package (Gruber *et al*., 2018).

### Gene Prediction and Functional Annotation Comparison

To compare the gene content between intercontinental populations of *L. tigrinus*, functional annotation was performed using the Funannotate v1.8.17 fungal annotation pipeline (Palmer & Stajich, 2020). Genomes were screened for contamination and repeat-masked before annotation (Supplementary Methods S7). Preprocessed genomes were then used for gene prediction with a combination of Augustus (Stanke *et al*., 2006), GenMark-ES (Borodovsky & Lomsadze, 2011), GlimmerHMM (Majoros *et al*., 2004), and SNAP (Korf, 2004) gene prediction software with transcript evidence from the Expressed Sequence Tag (EST) from the *L. tigrinus* (Lenti7) reference derived from MycoCosm (Grigoriev *et al*., 2014) to guide gene prediction. High-quality gene predictions were determined using EVidenceModeler (Haas *et al*., 2008), with equal weight given to all gene prediction methods and repeat regions incorporated into the EVM step (--repeats2evm) to improve gene model placement in masked regions. Functional annotation of predicted gene models was performed using the Funannotate “annotate” function, with the basidiomycota_odb9 BUSCO database guiding quality evaluation. Functional Annotation was then performed with InterProScan5 5.59_91.0 (Jones *et al*., 2014) and eggNOG-mapper v2.1.12 (Cantalapiedra *et al*., 2021). Finally, secreted and transmembrane protein prediction was performed with Phobius v1.01 (Käll *et al*., 2004) and the fast algorithm of SignalP 6 (Teufel *et al*., 2022).

### Morphological Observations and Fruiting Body Production

All specimens of *L. tigrinus* (both fresh collections and fungarium specimens) were visually assessed for the presence of a partial veil, or its remnants, and the secotioid membrane (Supplementary Table 5). In addition, selected high-quality iNaturalist observations of *L. tigrinus* were examined, including 685 observations from North America (2008-2023) and 377 from Eurasia (2025-2026). (Supplementary Table 5; Supplementary Figure 3).

To assess the veil development pattern exhibited by Eurasian *L. tigrinus*, two monokaryons from Hungary (NL.8115 and NL.8114, Supplementary Table 6) were mated and the resulting dikaryon was grown on approximately 150 ml of sterilized sawdust-bran medium and fruited under controlled conditions (Supplementary Methods S8). Fruiting bodies were observed over three days of development from primordium to maturity, after which they were dried and preserved. Additionally, the European lineage mushroom (X_Rohr_NL.8114), the North American lineage mushroom (GWAS), and the North American-European hybrid lineage mushroom TC_NL.8115 were observed during development and photographed at maturity (Supplementary Figure 4).

### Hybridization Tests and Growth Rate Assays

To assess hybrid vigor (as a proxy for fitness), monokaryotic isolates from five wild *L. tigrinus* mushrooms (F0) – from Hungary (NL.8114 and NL.8115), Germany (Rohr), and North America (FP.102501.T and SI.Lt.038) – were mated to produce four mushrooms (F1): 2 with only European parentage, 1 with only North American parentage, and 1 with hybrid (Europe and North American) parentage (Supplementary Table 6). Successful mating was confirmed by the presence of clamp connections (Supplementary Methods S8). Mushrooms were produced from the mated strains by inoculating and incubating each strain in the same manner as above.

Populations of monokaryotic progeny (F1 SSIs) were generated from F1 sporocarps including six isolates each from the two European lineages, 12 isolates from the hybrid lineage, and 12 isolates from the North American lineage. Growth assays were conducted in five replicate trials (Supplementary Table 7). The growth rate of the mycelium was then calculated by fitting the average daily radius to a linear model conducted in the base R statistical computing environment version 4.5.2. We compared mean growth rate between parental groups using an aligned rank transformed ANOVA with the model “rate ∼ origin + (1|trial_number) + (1|ssi_code)” and conducted post-hoc contrast tests using the R package ARTool (Kay *et al*., 2025). Additional Statistical tests including Shapiro-Wilk Test, Linear Mixed Effects Model (Bates *et al*., 2015), ANOVA, Kruskal-Wallis Test and PermANOVA (Dixon, 2003) were also conducted with full results reported in Supplementary Table 8.

### Variant Calling and Analysis of Parental Genomic Representation of Intercontinental Hybrid Crosses

Illumina reads from the parental monokaryons, experimentally generated hybrid, and natural isolates (Supplementary Table 6) were mapped to the haploid *Lentinus* FP-102501-T_SSI-5-1 parental reference genome using BWA-MEM2. Variants were called with GATK HaplotypeCaller, specifying a ploidy of one for the parental monokaryons and two for dikaryotic samples. SNPs were restricted to biallelic sites. Parent-diagnostic SNPs were identified as sites at which FP-102501-T_SSI-5-1 carried the reference allele and NL-8115_SSI-15-1 carried the alternate allele, requiring a minimum parental depth of 10× and genotype quality of 30. Genotypes in downstream samples were considered callable at a minimum depth of 8× and genotype quality of 20.

Downstream analyses were performed in R using parent-diagnostic SNPs to quantify parental genomic representation in the experimental hybrid Hyb7. For each callable site, NL-parent allele fraction was calculated from reference and alternate allele depths, with values of 0 and 1 representing exclusive FP- and NL-parent support, respectively, and 0.5 representing equal parental support. Genome-wide parental representation, interclass heterozygosity, and genotype-based hybrid index were calculated across diagnostic loci. Regional variation was evaluated in non-overlapping 50-kb windows, retaining windows containing at least 10 callable diagnostic SNPs and ≥70% callability. Window- and genome-wide summaries are reported in Supplementary Table 9. Filtering thresholds are given in Supplementary Methods S9.

### Analysis of Name Usage

To determine how often synonyms of *Lentinus tigrinus* have been used across literature from 1800-2022, a search of Ngram usage was performed using the Google © Books Ngram View (Michel *et al*., 2011) for “*Lentinus tigrinus*”, “*Panus tigrinus*”, “*Agaricus tigrinus*”, and “*Lentodium squamulosum*” with a smoothing value of 3. The terms “*Lentinus squamulosus*”, “*Lentinus ravenelii*”, and “*Lentinus schweinitzii*” were also searched but returned no results (Supplementary Figure 5). We also searched the Mycology Collections data Portal, MyCoPortal, (Miller and Bates, 2017; mycoportal.org/portal, accessed 2026-12-12) for fungarium specimens deposited as “*Lentinus ravenelii*”, “*Lentinus schweinitzii”*, and “*Lentodium squamulosum*”.

## Results

### Genome Sequencing, Assembly, and Quality Assessment

Genomes were generated from 39 specimens (Supplementary Table 2). An average coverage of 63x, ranging from 25x to 199x was achieved for non-fragmented libraries (n=35), and 190×, ranging from 159× to 215× for fragmented libraries (n=4) (see methods). BUSCO analysis yielded a range of 75% complete single copy orthologues (Lentinus_tigrinus_KM61383) to 98.6% (Lentinus_tigrinus_NL_8115), with an average complete score of 93.4% across the 41 genomes used for phylogenomic analysis (the four fragmented type-specimen assemblies had 29.0–58.1% complete BUSCOs). All quality control, sequencing, and assembly statistics are reported in Supplementary Table 3.

A hybrid Illumina and Oxford Nanopore assembly of Lenti7 (74 scaffolds, 40.96 Mb, 99.6% complete BUSCOs) served as the reference genome (Supplementary Results S1). The hybrid genome assembly of Lenti7 achieved a R-AQI score of 92.46 and S-AQI score of 88.91. All other assembly statistics can be found in Supplementary Table 4.

### Phylogenomic Analyses

Summary-coalescent analysis of genome sequences recovered a well-resolved phylogeny of *Lentinus*, with 30 of 38 branches receiving local posterior probabilities (LPP) of 1.0 (Figure 2; Supplementary Figure 1). One specimen identified as *L. concinnus* (DUKE 0348798) clustered separately from three other putative *L. concinnus* sequences; the genus-wide analysis of ITS sequences (see below) indicates that the DUKE collection is likely *L. squarrosulus* (sect. Rigidi) (Supplementary Figure S2). The remaining species of sect. *Tigrini* form a strongly supported clade, with *L. concinnus, L. retinervis* (including a genome from the type specimen), and an undescribed species from Guyana placed as the sister group to *L. tigrinus*.

**FIGURE 2:**
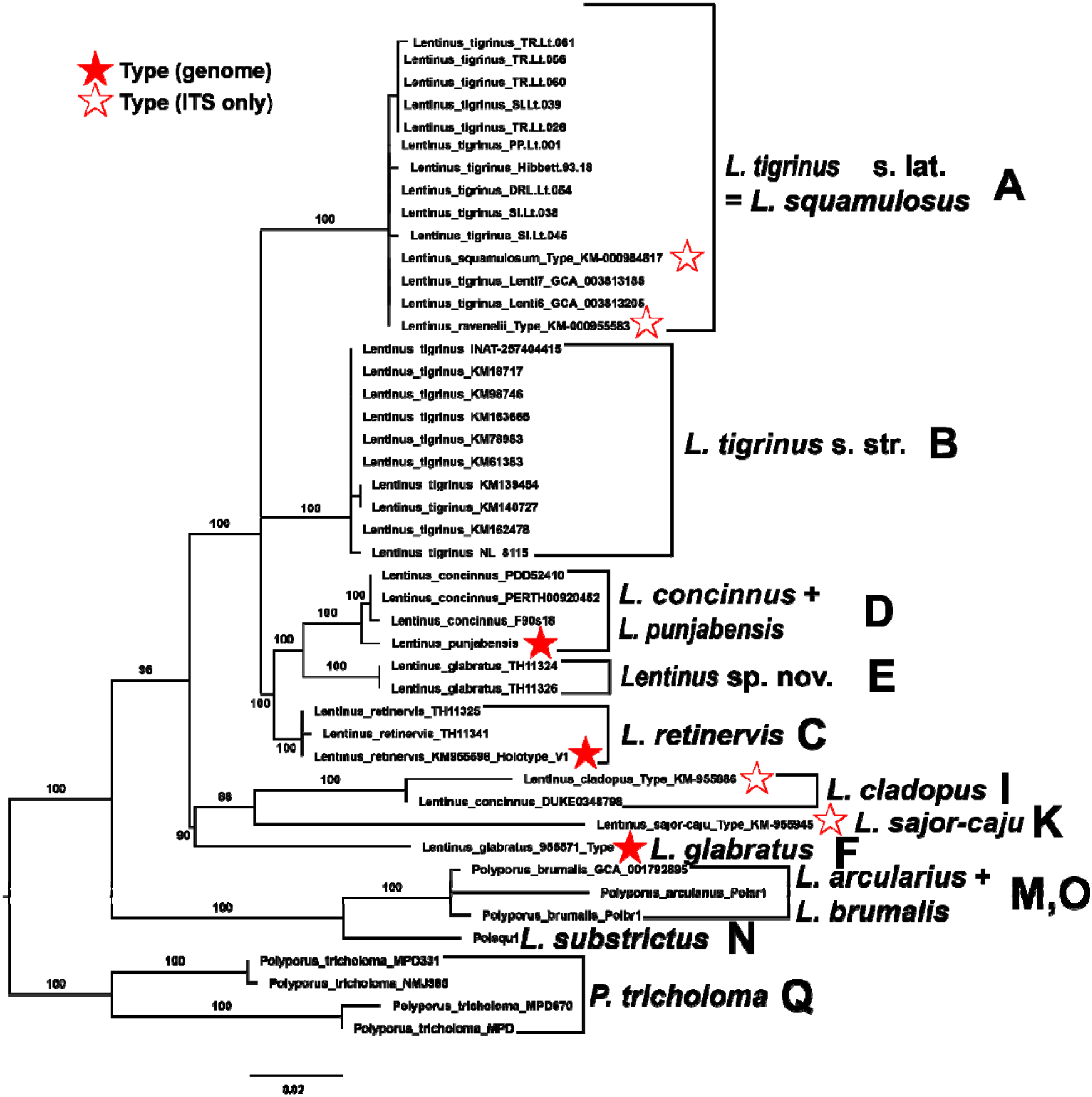
Phylogenomic analysis of *Lentinus* sect. *Tigrini* and type specimen validation. Phylogenetic reconstruction of *Lentinus* section *Tigrini* and outgroup taxa from *Lentinus* subgenus *Polyporellus* (Q) derived from ITS sequences of major species within the section with a constrained phylogenomic topology (ASTER species tree of the 41 genomes), to which ITS sequences from the four type specimens lacking genome assemblies (*L. squamulosum, L. ravenelii, L. sajor-caju*, and *L. cladopus*) were added. Branch support values represent local posterior probabilities estimated by ASTER from quartet frequencies among gene trees, whereas branch lengths were estimated from the concatenated alignment using IQ-TREE. Type specimen sequences are indicated with red stars.

Specimens identified as *L. tigrinus* resolved into two sister clades separated by a strongly supported internal node (LPP = 1.0). One clade comprised all North American material (LPP = 1.0), including multiple collections from Massachusetts, while the second clade contained European specimens from England, Italy, Hungary, and Portugal (LPP = 1.0). Branch lengths separating the North American and Eurasian lineages were substantially greater than variation observed within either clade, and the divergence between them exceeded that seen among several other recognized species in the genus. In contrast, within-clade relationships were shallow and weakly structured, characterized by short terminal branches and low support for internal subdivisions. Relationships of the poroid taxa and outgroups are described in Supplementary Results S2.

### Backbone-Constrained ITS Phylogenetic Analysis

ITS sequences derived from the type specimens of *L. squamulosum* (Ohio) and *L. ravenelii* (Georgia) were identical and nested in the North American *L. tigrinus* lineage with 100% BS support (Figure 2). The ITS sequences from the type specimens of *L. sajor-caju* and *L. cladopus* were placed in the clade containing *L. glabratus* and DUKE 0348798 (putatively *L. squarrosulus*), but monophyly of the group was weakly supported.

### Genus-Wide ITS Phylogeny

A total of 636 sequences of *Lentinus*, including poroid species, were retrieved from NCBI GenBank. After filtering out misidentified and low-quality sequences, the dataset included 442 sequences (69% of the total public dataset), with five sequences of *P. tricholoma* used as an outgroup. The phylogeny was divided into seventeen strongly supported (BS = 87-100%; avg. = 98%) clades, labeled A-Q in Figure 3 (which has collapsed clades outside of sect. *Tigrini*) and Supplementary Figure 2 (which is fully expanded). Twelve of the ITS-based clades are represented in the backbone-constrained ITS analysis (Figure 2). Forty-one ITS sequences were extracted from genomes, including those from the type specimens of *L. glabratus, L. punjabensis, L. retinervis*, and *Lentinus* sp. (Guyana). Four ITS sequences were derived from the type specimens of *L. squamulosum, L. ravenelii, L. sajor-caju*, and *L. cladopus*, for which there are no genome sequences.

**FIGURE 3:**
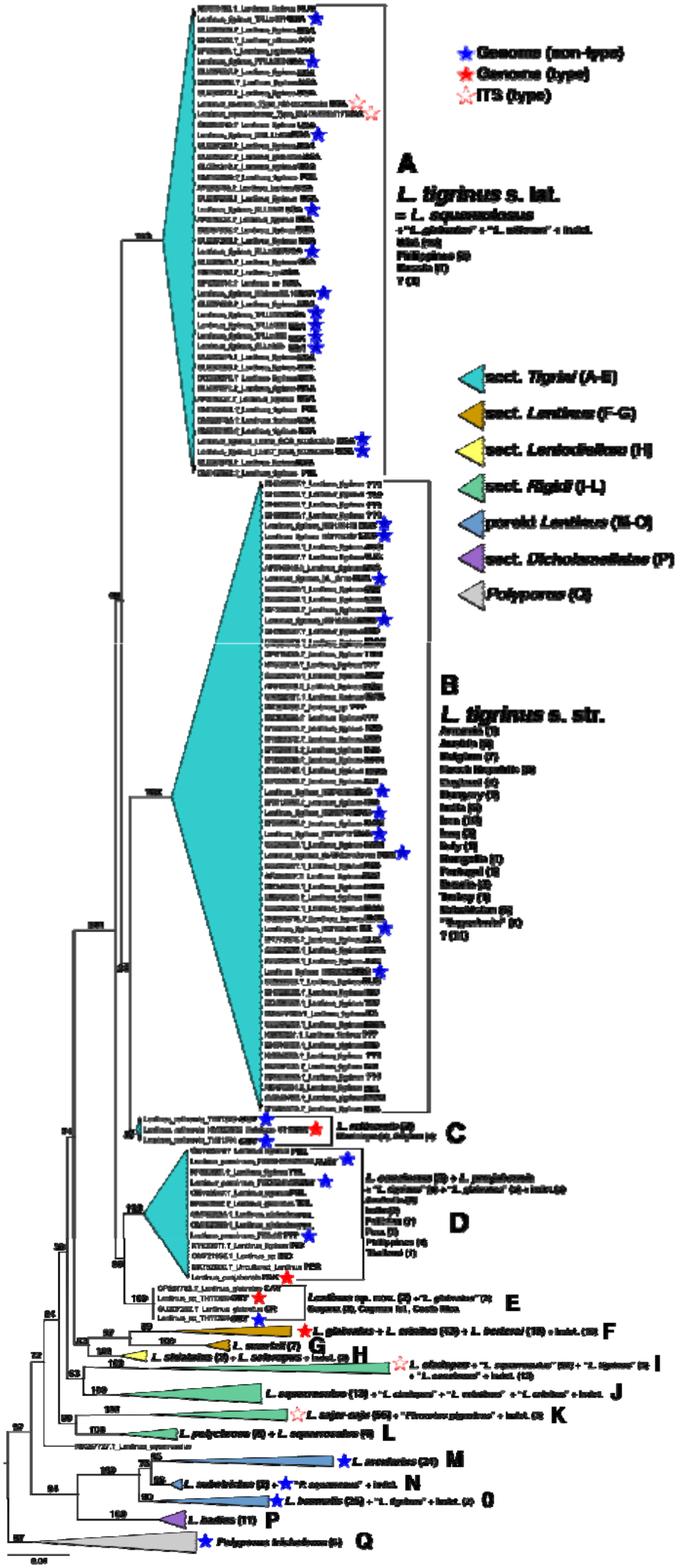
Phylogenetic analysis of *Lentinus* based on ITS sequences. Lineages representing sect. *Tigrini* are expanded and geographic origins of individuals are indicated. Sections are indicated by colored triangles for collapsed clades (see figure for key). Names in quotation marks are presumed misidentifications. Bootstrap values are indicated adjacent to branches. Red and blue stars indicate ITS sequences extracted from genomes of type and non-type specimens, respectively. Stars with red outlines indicate ITS sequences obtained from type specimens for which there are no complete genomes. Clades A-Q are discussed in the text. A fully expanded version of this tree is presented in Supplementary Figure 2.

*Lentinus tigrinus* was divided into two lineages, labeled clades A and B (BS = 100%). Pairwise comparisons between Clades A and B yielded a mean sequence divergence of 4.09% (range = 3.28– 8.93%; n = 2,700 pairwise comparisons), indicating substantial genetic differentiation between the two lineages. Clade A contains 45 ITS sequences, including the types of *L. squamulosum* and *L. ravenelii*. Forty sequences are from the USA, one is from Russia (Zmitrovich & Kovalenko, 2016), and three are reported from the Philippines. The provenance of these records is discussed in Supplementary Results S3. Clade B contains 60 sequences of *L. tigrinus* from Eurasia. The range of clade B extends from as far west as Portugal and England, and as far east as Mongolia and India, but it does not reach East Asia (based on available ITS squences).

The type specimen of *L. glabratus* is nested in a strongly supported (BS = 99%) lineage (clade F) that also contains 43 sequences identified as *L. crinitus*, ten identified as *L. berteroi*, and ten unidentified sequences (Figure 3). *Lentinus glabratus* was placed in sect. *Tigrini* by Pegler, whereas *L. crinitus* and *L. bertieri* are in sect. *Lentinus*. Except for the placement of the type specimen of *L. glabratus, Lentinus* sect. *Tigrini* was strongly supported as monophyletic (BS= 100%). In addition to the two clades corresponding to *L. tigrinus* sensu lato (clades A and B), sect. *Tigrini* includes three clades representing *L. retinervis* (clade C; BS = 87%); *L. concinnus* and *L. punjabensis* (clade D; BS = 100%), and the undescribed species from Guyana, Costa Rica, and the Cayman Islands (clade E; BS = 100%). Two sequences in clade E were deposited as *L. glabratus* (Figure 3).

Inspection of names assigned to ITS sequences indicates that misidentifications are common. Ten sequences deposited as *L. tigrinus* occur outside of clades A and B, including four sequences in clade D (*L. concinnus* and *L. punjabensis*), five sequences in clade I (*L. cladopus* and “*L. squarrosulus*”); and one sequence in clade O (*L. brumalis*). Other names in sect. *Tigrini* that appear to have been misapplied or are in need of taxonomic reconsideration include *L. glabratus* (seven sequences in clades A, D, E, and F) and *L. concinnus* (four sequences in clades D and I). Relationships among the other sections of Lentinus are described in Supplementary Results S4.

### Eurasian and North American Population Structure

Population genomic analyses was performed using specimens from North America (n=10) and from Europe (n=10). Variant calling against the Lenti7 reference produced in this study resulted in 4,351,007 informative single nucleotide polymorphisms (SNPs). Population level analysis showed clear structure between the North American and Eurasian populations, with ADMIXTURE analysis supporting an optimal ancestral value population of *K*=2 (Figure 4). Increasing the theoretical number of ancestral populations never yielded predicted gene flow between the North American and Eurasian populations, with only the North American populations exhibiting predicted gene flow with increasing values of *K* (Figure 4).

**FIGURE 4:**
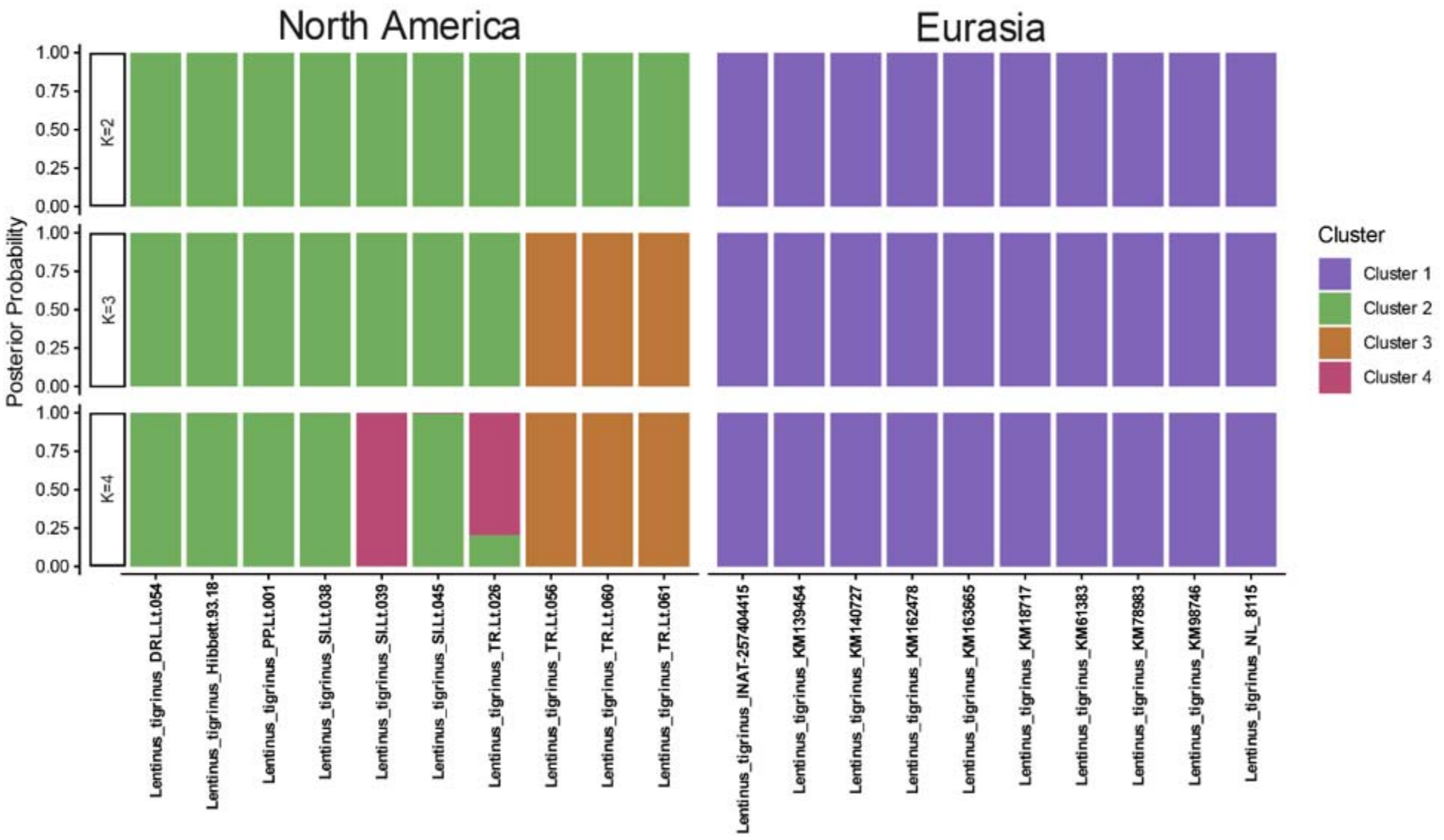
Population structure of *Lentinus tigrinus* sensu lato from North America and Eurasia. Ancestral population admixture for the North American (n = 10) and Eurasian (n = 10) populations inferred from 4,351,007 SNPs, for K = 2–4 ancestral populations. Each vertical bar is one individual, and colored to show the posterior probability of assignment to each genetic cluster. At K = 2, individuals separate by continent. At K = 3, the Eurasian samples stay a single cluster, while North American samples split into two groups: TR.Lt.056, TR.Lt.060 and TR.Lt.061 form one, and all other North American samples form the other. At K = 4, a further North American cluster appears, made up of SI.Lt.039 and most of the ancestry of TR.Lt.026.

Measurements of genetic diversity and fixation index (F_ST_) were also evaluated to assess genetic isolation of North American and Eurasian populations. Estimates of nucleotide diversity and heterozygosity were consistently lower in the Eurasian populations (*π*=0.068) compared to the North American populations (*π*=0.116). Because nucleotide diversity for biallelic SNP data reflects expected heterozygosity, these results indicate greater standing genetic variation within the North American lineage. Pairwise F_ST_ estimates indicated strong genetic differentiation between both populations (F_ST_=0.87).

### Functional Annotation and Differentiation Between North American and European Populations

Functional annotation identified substantial differences between North American and European populations of *L. tigrinus* (Figure 5). North American genomes contained more predicted protein-coding genes than European genomes (19,779 ± 851 versus 13,722 ± 864 genes) and consequently had higher absolute numbers of most annotated functional features (Supplementary Results S5).

**FIGURE 5:**
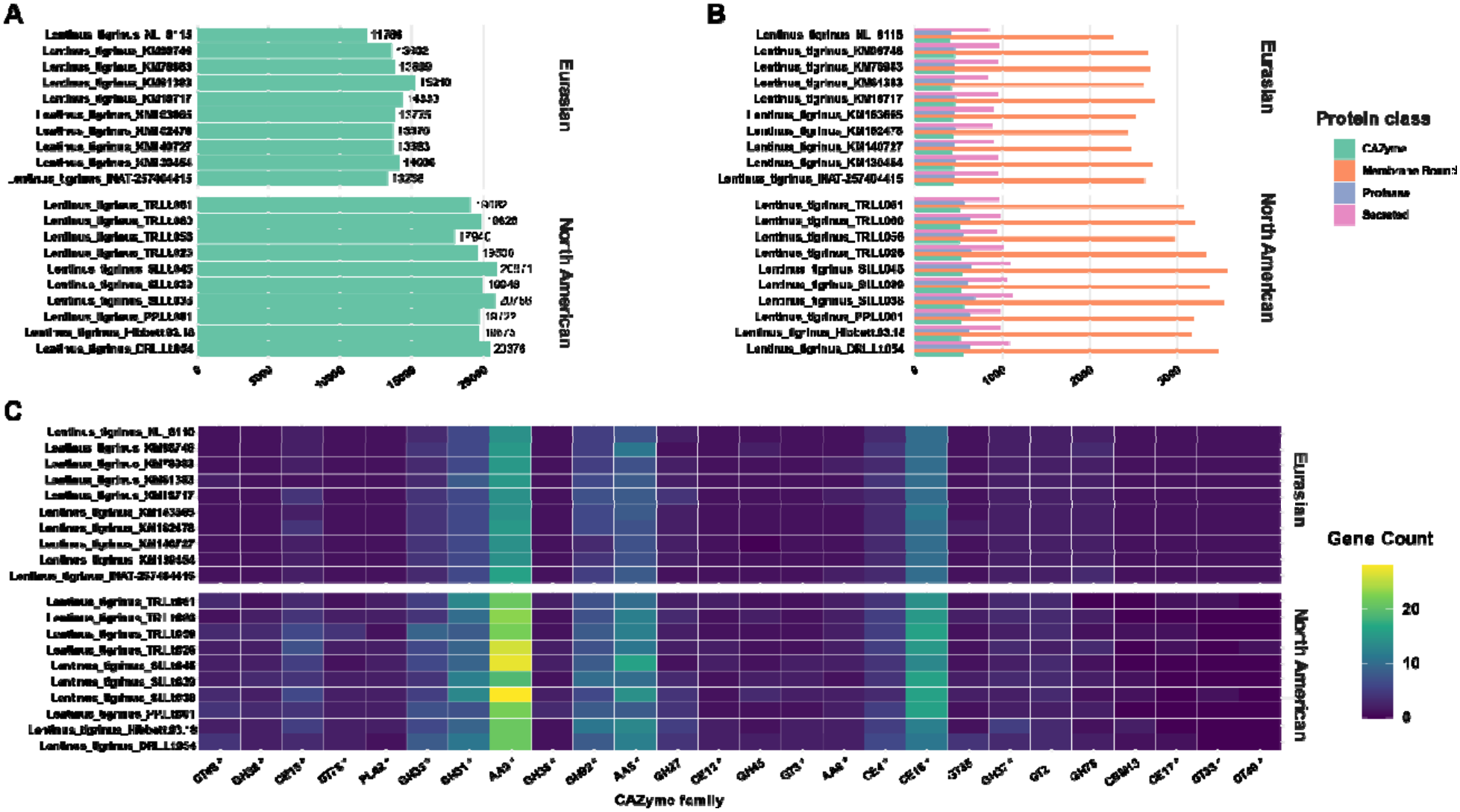
Comparison of predicted gene content between Eurasian (top) and North American (bottom) populations of *Lentinus tigrinus*. (A). Total number of predicted protein-coding genes per genome. **(B)** Number of predicted genes per genome assigned to four functional classes: carbohydrate-active enzymes (CAZymes), membrane-bound proteins, proteases, and secreted proteins. **(C)** Heat map of gene copy number for the 25 CAZyme families that differ most between populations. These are ranked by the absolute log2 ratio of mean copies per genome and limited to families averaging at least one copy per genome in either population. Families are ordered from most expanded in North American genomes (left) to most expanded in Eurasian genomes (right). Gene count is shown as a color gradient from dark blue (low) to yellow (high). Asterisks mark families whose copy number differs significantly between populations (Wilcoxon rank-sum test, Benjamini–Hochberg adjusted p < 0.05).

When normalized by the total number of predicted genes, however, several functional classes were proportionally more abundant in European genomes. European populations contained higher relative abundances of five of the six major CAZyme classes, including glycoside hydrolases (16.29 versus 13.52 per 1,000 genes), glycosyltransferases (4.51 versus 3.52), auxiliary-activity enzymes (8.52 versus 7.50), polysaccharide lyases (1.28 versus 1.05), and carbohydrate-binding modules (0.44 versus 0.29). Proteases were also slightly more abundant relative to total gene number in European genomes (33.1 versus 31.3 per 1,000 genes), as were secreted proteins (66.7 versus 51.6). These differences extended to broad COG functional categories, with 16 of 24 categories differing significantly between populations after multiple-testing correction.

Despite the generally greater proportional representation of annotated functions in European genomes, several COG categories were enriched in North American populations, including replication, recombination and repair; defense mechanisms; cell-wall/membrane/envelope biogenesis; and secondary metabolite biosynthesis, transport and catabolism. Secondary-metabolism-associated genes occurred at 48.5 per 1,000 predicted genes in North American genomes compared with 46.2 in European genomes. Overall, the two populations differed both in total predicted functional gene content and in the relative representation of specific metabolic and cellular functions.

### Morphological Observations

The dikaryon produced by crossing *L. tigrinus* SSIs NL.8115 and NL.8114 from Hungary fruited on sawdust-bran medium. Consistent with the description of *L. tigrinus* by Pegler (1983), young fruiting bodies had an ephemeral partial veil that left a cortinate annulus on the stipe apex in mature basidiomata (Figure 6). The partial veil could also be observed in 93 iNaturalist records and 3 fungarium specimens of *L. tigrinus* from Europe (Supplementary Table 5). In contrast, none of the *L. tigrinus* individuals from North America that were collected, fruited in culture, received from fungaria, or observed on iNaturalist ever showed a partial veil (Figure 6; Supplementary Table 5). The secotioid form is commonly recorded in iNaturalist observations in North America but has not been reported from European populations of *L. tigrinus* (Supplementary Table 5; Supplementary Figure 3).

**FIGURE 6:**
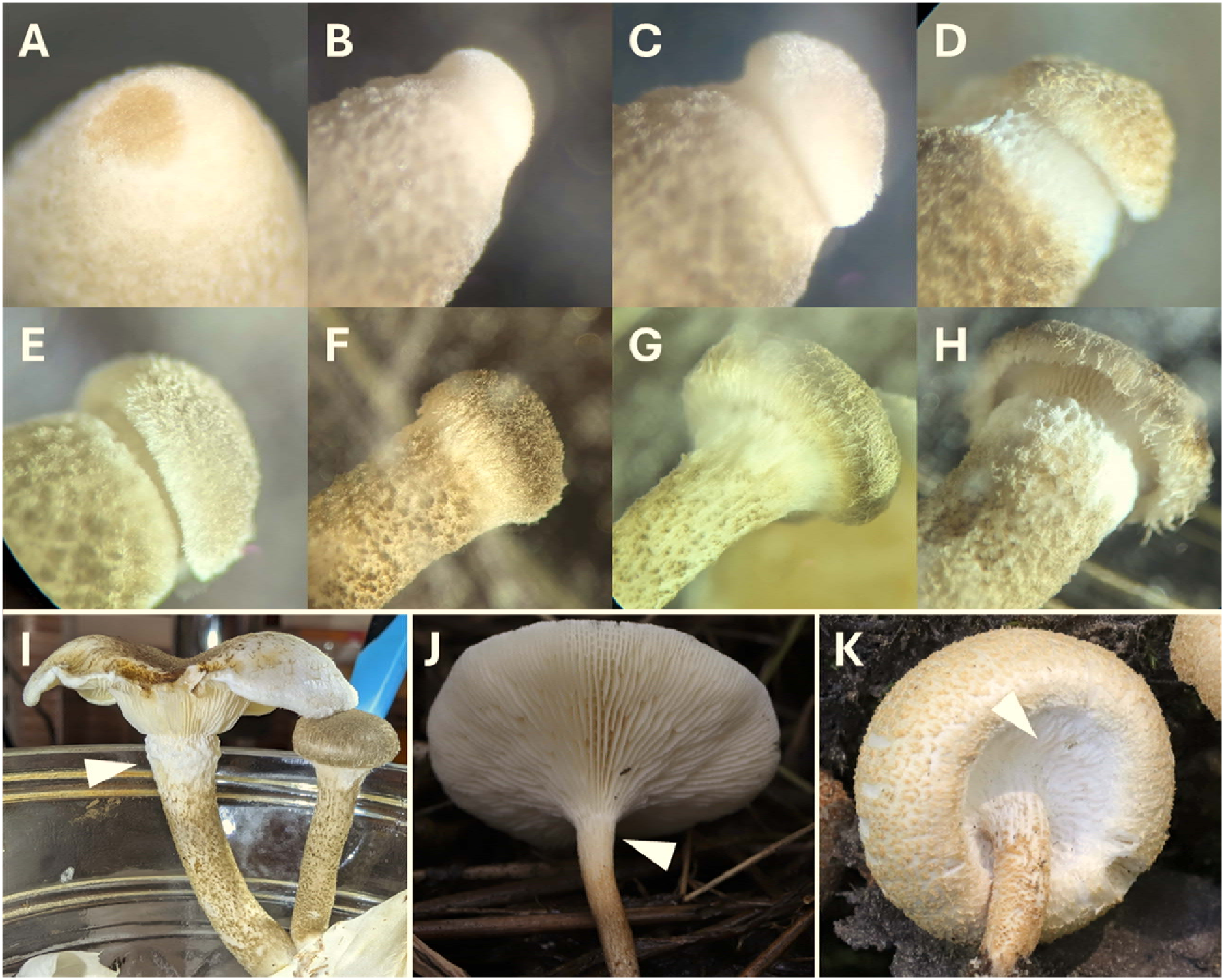
Morphological features that distinguish European *Lentinus tigrinus* and North American *L. tigrinus*. (A-H) Primordium development of *L. tigrinus* dikaryon from NL.8115 and NL.8114. (I) Mature European *L. tigrinus* (dikaryon from NL.8115 and NL.8114) with superior fibrillose annulus indicated by an arrowhead. (J) Mature North American *L. tigrinus* (TR.Lt.020) lacking an annulus indicated by arrowhead. (K) Mature North American *L. tigrinus* (TR.Lt.012) with secotioid membrane indicated by arrowhead.

### Hybridization Tests and Growth Rate Assays

Monokaryotic progeny (SSIs) were derived from three European (NL.8114_SSI.4, NL.8115_SSI.15 Rohr_SSI.8.A) and two North American (FP.102501.T_SSI.5.A, SI.Lt.038) parental lineages (Figure 7A, Supplementary Table 6). The four resulting F1 dikaryons were grown to mature mushrooms, from which SSIs were obtained. Radial growth rates of six SSIs each of the NL.8114_SSI.4 × NL.8115_SSI.15 and NL.8114_SSI.4 × Rohr_SSI.8.A crosses, and twelve SSIs of each of the FP. 102501.T_SSI.5 × NL.8115_SSI.15 and SI.Lt.038_SSI.4 × SI.Lt.038_SSI.6 crosses were measured across 5 separate trials (Supplementary Table 7). Radial growth increased linearly through time for all cultures, and linear models fit to the mean daily colony radius provided a single growth-rate estimate per plate. Growth rate differed significantly among compatibility groups (ART ANOVA: *F*_*2, 33*_ = 8.2646, *p* = 0.0012; Supplementary Table 8). Post-hoc tests showed that SSIs derived from North American or European origins (i.e., products of intracontinental crosses) grew 76% faster than those from North American-Eurasian hybrids (*F*_*2, 33*_ = 8.2646, *p* = 0.0012311; Figure 7B). No difference was observed in the average growth rate between the North American (0.376 cm day^−1^) and European (0.367 cm day^−1^) parental isolates.

**FIGURE 7:**
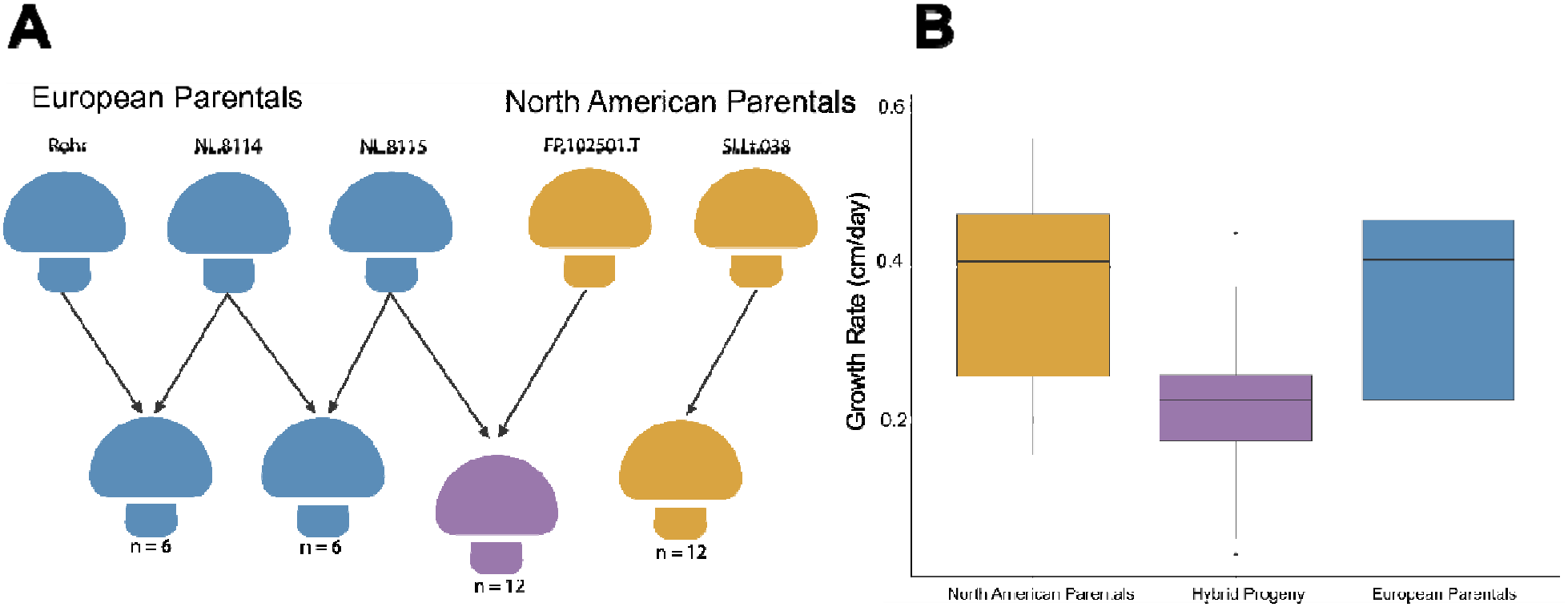
Crossing scheme and hybrid vigor of North American and Eurasian progeny. (A) Schematic of parental strains chosen for hybrid vigor assays with blue icons representing European individuals, orange icons representing North American individuals, and purple icons indicating the intercontinental hybrid. (B) Box and whisker plot displaying radial mycelial growth per day of parental strains and progeny measured over the course of four days, with minimum and maximum measurements denoted by the vertical line and the median measurement by the horizontal.

### Genomic Signatures of Parental Inheritance Bias of Hybrid Lentinus

Genotypes at parent-diagnostic SNPs confirmed representation of both parental genomes in the experimentally generated hybrid Hyb7 (Figure 8; Supplementary Table 9). Of 398,006 diagnostic sites, 391,043 (98.3%) were callable in Hyb7, of which 380,896 (97.4%) were heterozygous. Despite this extensive interclass heterozygosity, parental allele representation showed a slight bias toward the FP parent (4.4%), which could be due to larger genome size of the North American lineages, but requires further characterization. Across all callable sites, 52.2% of read support corresponded to FP alleles and 47.8% to NL alleles, while the median NL allele fraction among heterozygous sites was 0.491. At the SNP level, 75.7% of sites were classified as balanced, whereas 4.6% were strongly FP-dominant and only 0.06% were strongly NL-dominant.

**FIGURE 8:**
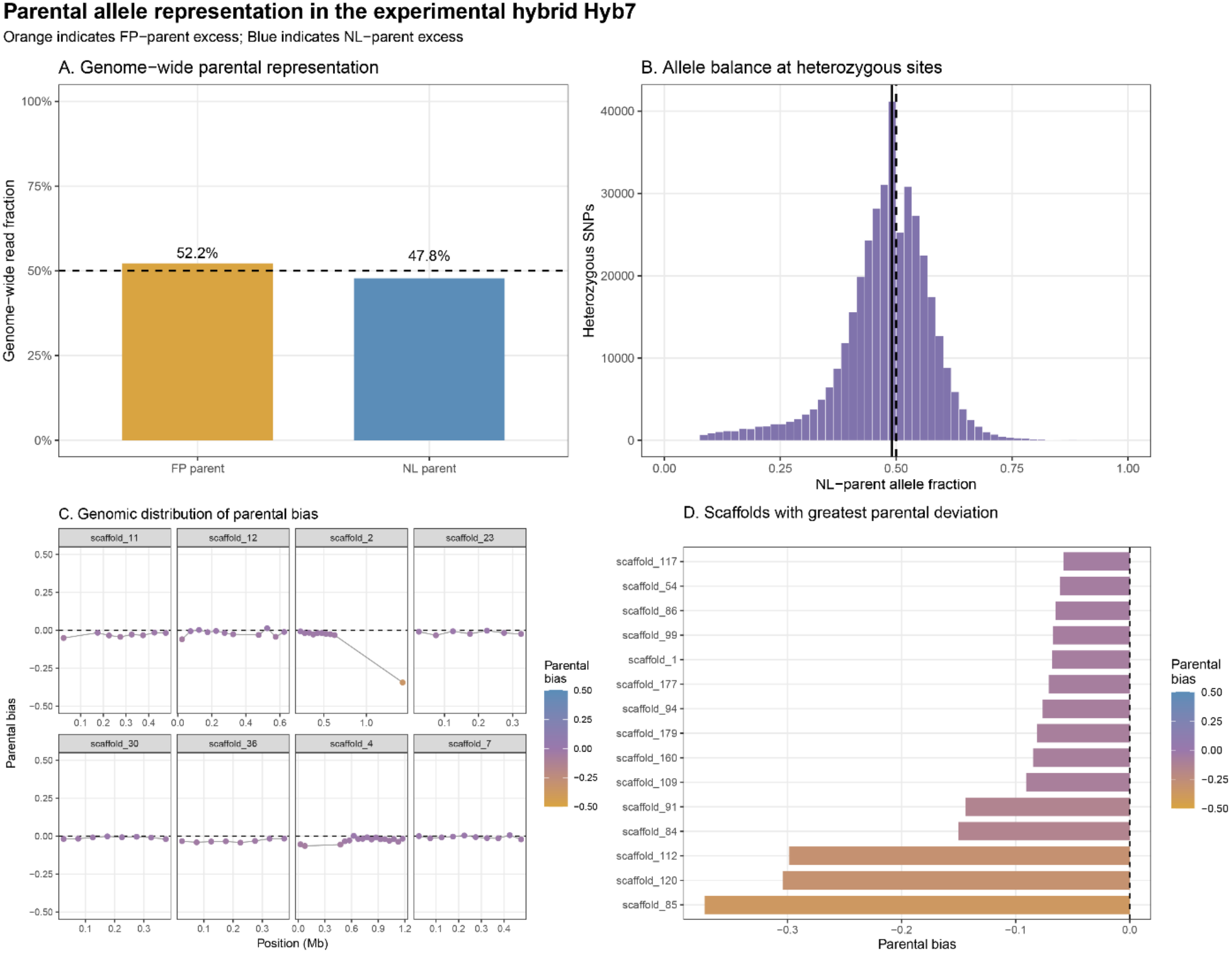
Genomic parental bias in the experimental North American × Eurasian hybrid strain Hyb7 of *Lentinus tigrinus*. (A) Genome-wide proportion of reads assigned to each parent: FP (North American; 52.2%) and NL (Eurasian; 47.8%). The dashed line marks the 50% expected under equal parental contribution. (B) Distribution of the NL-parent allele fraction across heterozygous SNPs. The dashed line marks the expected 0.5, and the solid line marks the observed median. (C) Parental bias along the eight largest scaffolds, calculated in windows and plotted by position (Mb). (D) The 15 scaffolds with the greatest deviation from equal parental representation. In C and D, parental bias is calculated as (NL − FP)/(NL + FP), so negative values (orange) mark an excess of FP-parent alleles and positive values (blue) mark an excess of NL-parent alleles.

This asymmetry was localized rather than genome wide. Among 297 callable 50-kb windows, 280 (94.3%) were classified as balanced and 17 (5.7%) as FP-biased, with no windows classified as NL-biased. The median NL allele fraction across windows was 0.477 and the median absolute parental bias was 0.025. Thus, Hyb7 retained both parental genomic backgrounds across most of the genome, but localized departures from equal parental representation were consistently biased toward the FP parent.

### Analysis of Name Usage

The names *Lentinus tigrinus, Panus tigrinus, Agaricus tigrinus*, and *Lentodium squamulosum* all appear in the Google corpus of digitized literature, but there are no records of *Lentinus ravenelii* or *Lentinus schweinitzii* (Supplementary Figure S5). The most frequently used name is *Lentinus tigrinus*, but *Panus tigrinus* has been a close competitor ever since Singer proposed the combination in 1951. *Lentodium squamulosum* was most frequently used in the early 20^th^ century but continues to appear in later texts, including field guides (Singer, 1951; McKnight & McKnight, 1987; Roberts, 2013). Similarly, a search of MyCoPortal revealed 123 specimens that have been deposited in fungaria under the name *Lentodium squamulosum*, with the most recent collections from 1987, 1974, and 1959, whereas there are only 19 collections deposited as *Lentinus ravenelii*, with the most recent from 1917, and four collections deposited as *L. schweinitzii*, with the most recent from 1902.

## Discussion

The results presented here support the view that the North American and Eurasian populations of “*L. tigrinus*” represent two distinct species. North American and Eurasian populations form strongly supported phylogenetic lineages; population genomic analyses reveal extreme differentiation and no detectable contemporary admixture; geographically structured morphological differences distinguish the populations; and experimental crosses reveal reduced performance in progeny of intercontinental hybrids despite the ability of parental monokaryons to form dikaryons, fruit, undergo meiosis, and produce viable spores. Taken together, these results indicate that the two populations are independently evolving lineages between which effective gene flow is strongly restricted, despite retention of some components of ancestral mating compatibility.

### Type Sequencing Validates Evolutionary Lineages with Correct Taxonomy

Historical type specimens are critical for determining the correct application of species names. Type specimens are the only objective anchors for species names, but for most of the history of molecular systematics they have been effectively unusable, because the DNA in 19^th^-century fungarium material is fragmented and present in low copy number, and destructive sampling of irreplaceable vouchers was difficult to justify for an uncertain result. Shotgun sequencing of degraded templates has largely removed both obstacles, and “museomics” is now a routine part of taxonomic practice (Bradshaw *et al*., 2024, 2026; Varga *et al*., 2025; Antonelli, 2026). The identical ITS sequences from the types of *Lentodium squamulosum* and *Lentinus ravenelii*, both nested within the North American lineage with 100% bootstrap support and directly support the synonymy of the two species names.

The correct name for the North American species is not unambiguous. A particular challenge is posed by *Lentinus schweinitzii*. Pegler (1983) placed *L. schweinitzii* in synonymy with *L. tigrinus*, but he did not list the type of *L. schweinitzii* among the specimens that he examined. Similarly, Fries (1828) renamed *A. denticulatus* as *L. schweinitzii*, but there is no evidence that he examined the type material either (Fries, 1828). The original description of *L. schweinitzii* (as *Agaricus denticulatus*) has insufficient detail to confirm its identification (Schweinitz, 1822). To fix the correct application of the name *L. schweinitzii*, it would be necessary to examine the type specimen, but it appears to have been lost (Sam Bucciarelli, curatorial assistant, PH, pers. comm.).

Because *L. tigrinus* is typified by Bulliard’s 18^th^-century illustration from France, the name *L. tigrinus* is necessarily associated with the Eurasian lineage. Several names have historically been applied to North American material, including *L. schweinitzii, L. ravenelii*, and *L. squamulosum*. Sequencing historical type specimens provides direct evidence connecting at least two of these names to the North American lineage. The identical ITS sequences of the types of *L. ravenelii*, and *Lentodium squamulosum* demonstrates that both names refer to the lineage treated by Pegler (1983) as North American *L. tigrinus*.

*Lentodium squamulosum, L. ravenelii*, and *L. schweinitzii* were described in 1895, 1849, and 1825, from Ohio, South Carolina, and North Carolina (respectively). By the principle of priority (Turland *et al*., 2025), the correct name for the North American species may be *L. schweinitzii*, but there would be two problems with this choice. First, a neotype would be required. Second, the name *L. schweinitzii* has seemingly never been used in the taxonomic literature (Supplementary Figure 5), outside of its citation as a synonym by Pegler, and is non-existent in common usage. The next-oldest name is *L. ravenelii*, but this name has also been rarely used. In contrast, *Lentodium squamulosum* appears regularly in the mycological literature from the late 19^th^ century through the middle 20^th^ century (Kauffman, 1918; Martin, 1956; Bobbitt, 1965; Rosinski & Robinson, 1968) (Supplementary Figure 5). Similarly, few fungarium specimens have been deposited as *L. raven*elii or *L. schweinitzii*, and none more recent than 1917, whereas specimens have been deposited in fungaria as *L. squamulosum* as recently as 1987.

Both *L. schweinitzii* and *L. ravenelii* are “eponyms”, taxonomic names that honor individual people. Some authors have argued that eponyms should be abandoned, because they are not descriptive and often reflect historical biases and inequality in science (Guedes et al., 2023). In this view, a name honoring Henry William Ravenel, a plantation owner who vigorously defended the institution of slavery (Haygood, 1987), is far from ideal.

We therefore propose to employ a new nomenclatural combination for the North American species, as *Lentinus squamulosus*. Because *L. schweinitzii* (1825) and *L. ravenelii* (1849) both antedate *Lentodium squamulosum* (1895), this choice requires formal conservation, which we will propose separately from this work. *Lentinus tigrinus* sensu stricto is accordingly restricted to Eurasia, where ITS data place it from Portugal and England east to Mongolia and India. Its reported occurrence in Africa, and the anomalous records from Russia and the Philippines attributable to *L. squamulosus*, remain to be confirmed with new collections.

### Phylogenomic and ITS evidence Reveal Persistent Intercontinental Divergence

Our phylogenomic analyses reinforce the initial ITS-based observation of Grand et al. (2011) who first resolved North American and Eurasian *L. tigrinus* as sister lineages. The two lineages are not merely reciprocally monophyletic at one marker; they are separated by a divergence of the magnitude that characterizes species elsewhere in the genus. Thus, the geographic structure previously observed using ITS does not appear to represent stochastic variation at a single locus but instead reflects genome-wide evolutionary divergence. Our results challenge the broad treatment of *L. tigrinus*, in which North American and Eurasian populations were retained within a single species. Rather than forming a single geographically widespread lineage with shallow regional structure, *L. tigrinus* sensu lato comprises two deeply differentiated sister lineages corresponding predominantly to North America and Eurasia. The value of constraining ITS analyses with the phylogenomic backbone is discussed in Supplementary Discussion S2.

The genus-wide ITS analysis also highlights broader taxonomic problems within *Lentinus*, including ten sequences deposited as *L. tigrinus* that fall outside the two *L. tigrinus* lineages (Supplementary Discussion S1). All in all, morphology-based species identification in *Lentinus* and related polypores appears to be challenging, further emphasizing the importance of connecting molecular lineages to type material rather than relying exclusively on names assigned to contemporary sequence records.

### Population Genomics Indicates Strong Reproductive Isolation in Nature

Reciprocal phylogenetic differentiation alone does not demonstrate complete reproductive isolation because independently evolving lineages may continue to exchange genes through occasional hybridization (Matute & Sepúlveda, 2019; Steensels *et al*., 2021). Geographically structured sampling, incomplete lineage sorting, and simple isolation by distance can all generate well-supported, geographically coherent clades within a single species, and coalescent species delimitation methods are known to conflate population structure with species boundaries when applied without independent evidence (Sukumaran & Knowles, 2017b). Population genomics therefore provide an important additional test of whether the laboratory compatibility observed between North American and Eurasian *L. tigrinus* is reflected by the exchange of alleles between populations under natural conditions or not. Population structure analyses resolved North American and Eurasian samples as distinct genetic clusters, with no individual showing intercontinental mixed ancestry at any K (Figure 4). ADMIXTURE supported K = 2 as the optimal model, corresponding to the two geographic populations, and increasing K did not reveal evidence of intercontinental ancestry. Pairwise differentiation was correspondingly high (FST=0.87), a value that in most systems would be interpreted as functionally isolated rather than as restricted gene flow between conspecific populations (Holsinger & Weir, 2009). Further, nucleotide diversity was roughly twice as high in North America (*π* = 0.116) as in Eurasia (*π* = 0.068), despite North American sampling being concentrated in Massachusetts while Eurasian sampling spanned from Portugal to Hungary. The difference in standing variation between populations may additionally reflect their demographic histories. This pattern should be interpreted cautiously because of differences in geographic sampling, but it suggests that the genomic distinction between the populations is not simply an artifact of broader sampling within Eurasia. More extensive sampling, particularly from Asia and from additional regions of North America, will be necessary to reconstruct the demographic history of both lineages. Together, these results indicate that the two lineages represent highly differentiated gene pools with little or no detectable recent genetic exchange.

### Morphological Differentiation and Genomic Content are Geographically Structured

Morphology remains important for species recognition in *L. tigrinus* sensu lato, particularly in the field and for community mycologists. The informative characters turn out to be developmental rather than static: the presence of an ephemeral partial veil, visible only in young Eurasian basidiomes and leaving a cortinoid annulus that is easily lost in dried material (Figure 6), and the secotioid polymorphism, which is common in North America and unknown from Eurasia. The secotioid form in North America is distinctive, and it is entirely absent from Eurasia, but the agaricoid forms on both continents are similar. The one character that seems to distinguish Eurasian material from agaricoid specimens in North America is the partial veil, which is subtle and ephemeral. Pegler (1983, p. 45) described the annulus of *L. tigrinus* as being “present as a fibrillose, cortinoid zone immediately below the lamellae attachment, creamy white, evanescent.” It seems that he did not realize that the veil is absent from North American material, although he cited fifteen specimens of *L. tigrinus* from Canada and the USA in his monograph.This is understandable, because the partial veil is most easily seen in fresh specimens at an early stage of development (Figure 6), whereas Pegler’s monograph is based primarily on herbarium materials, including collections of mature specimens going back to the 19^th^ century. Thus, the two lineages differ not simply in the presence of tissue enclosing the hymenophore but in developmental functions underlying fruiting-body construction. These characters provide phenotypic evidence consistent with the separation of the two populations into separate species.

In addition to phenotypic separation, the broad genomic content of the European and North American populations exhibits geographic structuring. Closely related fungal species can differ substantially in ecological function despite limited morphological differentiation, particularly in gene families associated with substrate utilization, including carbohydrate-active enzymes and proteases (Nagy *et al*., 2017; Hage *et al*., 2021). Thus, differences in predicted functional repertoires can provide an additional axis for distinguishing otherwise morphologically similar lineages. North American genomes contained approximately 44% more predicted protein-coding genes than European genomes and consequently had higher absolute numbers of CAZymes, proteases, secreted proteins, and other annotated functional genes. However, normalization by total predicted gene number revealed differences in the composition of these repertoires rather than uniform functional expansion. European genomes had proportionally greater representation of five of the six major CAZyme classes, including glycoside hydrolases, glycosyltransferases, auxiliary-activity enzymes, polysaccharide lyases, and carbohydrate-binding modules, as well as slightly greater relative representation of proteases and secreted proteins.

### Experimental Hybridization Reveals Reproductive Isolation Beyond Dikaryon Formation

Consistent with Grand et al. (2011), North American and Eurasian monokaryons were capable of mating and forming clamp-bearing dikaryons. We extended these experiments through subsequent stages of the life cycle and found that intercontinental dikaryons could also form mature fruiting bodies and produce viable single-spore progeny. If mating compatibility were assessed only through these criteria, there would therefore be little evidence for a reproductive barrier between the two lineages.

The persistence of laboratory compatibility between strongly differentiated fungal lineages is not unexpected. Reproductive isolation is a process rather than a binary character, and different barriers can arise at different stages of divergence. In an allopatric system such as North American and Eurasian *Lentinus*, there may also be little selective pressure for reinforcement of prezygotic barriers because the populations rarely, if ever, encounter one another naturally. Mating-recognition systems may consequently remain compatible long after other portions of the genomes have diverged.

Clamp formation demonstrates mating compatibility at an early stage of the reproductive process, but it does not demonstrate gene flow or provide clues to the fitness of progeny. The population genomic data presented here provide no evidence that in vitro mating compatibility reflects gene flow between European and North American populations of *L. tigrinus* sensu lato. Geographic isolation across the Atlantic undoubtedly contributes to this pattern, but our analyses cannot distinguish the relative contributions of geographic separation and intrinsic reproductive barriers to the absence of contemporary admixture. However, the experimental crosses and hybrid-outbreeding depression suggest that intrinsic barriers have accumulated between the Eurasian and North American lineages.

### Postzygotic Effects may Drive Outbreeding Depression, and Hybrids Show no Inheritance Bias

A critical comparison in interpreting the possible hybrid vigor effect is to compare the phenotype of growth compared to the parental lineages themselves. *Lentinus* presents a saprophytic lifestyle, as such establishment of an extensive and robust mycelial network is required for individual success. If hybrids exhibited greater vigor than their parental strains, it would be expected that experimentally derived progeny of Eurasian and North American populations could outcompete purebred native strains. However, the performance of their progeny revealed a different pattern. North American and European parental isolates exhibited nearly identical average growth rates, 0.376 and 0.367 cm day^−1^, respectively. Thus, neither geographic lineage was intrinsically characterized by substantially slower vegetative growth under the conditions used in our experiments. In contrast, isolates derived from the intercontinental hybrid background grew more slowly than the parental isolates, while hybrid-derived progeny were also substantially slower than progeny of intracontinental crosses (Supplementary Tables 7 and 8). Our finding of reduced vigor in intercontinental hybrids suggests that intrinsic barriers to gene flow evolve gradually and lag behind allopatric speciation. Similar results have been obtained in other Agaricomycetes including *Trichaptum* by Lu et al. (2024), *Schizophyllum commune* (James *et al*., 2001) and *Armillaria*, where geographically or genetically divergent lineages remain capable of mating and, in some cases, produce recombinant progeny (Baumgartner *et al*., 2012), indicating that reproductive isolation in mushroom-forming fungi may accumulate slowly. The comparison with parental growth rates is discussed further in Supplementary Discussion S3.

Together, these analyses demonstrate that the reduced performance of inter-lineage hybrids occurs in a genetically verified admixed background. Reduced hybrid performance therefore cannot be explained by failure of one parental genome to become established and is instead consistent with reduced fitness arising from interactions between divergent parental genomes.

Despite their substantial genomic divergence, the lineages retain sufficient compatibility to mate, establish a dikaryon containing both parental genomes, produce a fruiting body, and complete meiosis. Reduced performance therefore emerges downstream of initial mate recognition and dikaryon formation, indicating that reproductive barriers have accumulated despite retention of ancestral mating compatibility. Together, genomic and experimental-cross data support an emerging barrier to gene flow in which hybridization remains possible, but the fitness consequences of combining divergent genomic backgrounds may limit successful genetic exchange between the lineages.

## Acknowledgements

For loans of specimens used in this research, we are grateful to the curators of fungal collections at the Royal Botanic Gardens KEW (K), Duke University (DUKE), New Zealand Institute for Bioeconomy Science (PDD), Humboldt State University (HSC-F), Instituto de Pesquisas Ambientais (SP), Queensland Herbarium & Biodiversity Science (BRI), the Western Australian Herbarium (PERTH), and the Università degli Studi di Padova (PAD). For facilitation of fieldwork, we thank the Massachusetts Audubon Society, who granted permission to collect specimens at the Ipswich River Wildlife Sanctuary, and the Illinois Mycological Association and Field Museum of Natural History (Matthew Nelsen, Patrick Leacock, and Lorinda Sues), who supported collecting activity in Illinois. James Mitchell (Harvard Univesity Herbaria) offered helpful advice regarding the taxonomic and nomenclatural history of *Lentinus schweinitzii*, and Sam Bucciarelli kindly looked for specimens of *Agaricus denticulatus* (=*L. schweinitzii*) in the Schweinitz Herbarium in the Academy of Natural Sciences of Drexel University (PH). Manfred Binder, László G. Nagy, and Maricel Patino provided specimens from personal collections in Germany, Hungary, and Portugal (respectively), Ivan Zmitrovich provided documentation of a specimen in RAS, and Gerard Verkleij provided information about an accession of “*Lentinus villosus*” from the Westerdijk Biodiversity Institute. Adam Benner, Alisha Millican, Larry Millman, and Theresa Park, and others have also donated specimens for our research in *Lentinus*. We are especially grateful to Karen Hughes and Ron Petersen for providing materials from the CULTENN culture collection. This research was supported by NSF awards DEB-2333266 to DSH and JFT, DEB-1556338 to TWH, with M. Barrett funded by the Australian Biological Resources Study Grants Program, grant NTRGII000045. M.P.C.S. acknowledges fellowship support from the São Paulo Research Foundation (FAPESP, grant no. 2025/26910-0). N.M.J. acknowledges financial support from FAPESP (grant no. 2018/15677-0) and the National Council for Scientific and Technological Development (CNPq, grant no. 300700/2026-1). Additional funds were also received from the Peter B. and Andrea D. Klein professorship to DSH.

## Data Accessibility and Benefit-Sharing

### Data Accessibility Statement

All DNA barcoding sequences and raw genomic sequencing data have been deposited in the NCBI GenBank and the Sequence Read Archive (SRA) under Bioproject number PRJNA1480728. Accession numbers and Genome assembly statistics, where applicable, are reported in Supplementary Table 3. All type specimens derived molecular data have also been provided for RefSeq designation and curation. Supplementary data, including raw phylogenetic analysis, functional annotations, and VCF files, can be accessed from the Open Science Framework (OSF) repository at 10.17605/OSF.IO/SF5BA.

### Benefit-Sharing Statement

Research collaborations were developed with scientists from the countries providing genetic samples, including the United States, Australia, Brazil, and China. All collaborators are included as co-authors, results of the research have been shared with the provider communities and the broader scientific community. Specimens and genetic material were obtained in compliance with the Nagoya Protocol and relevant permits (see Materials and Methods). Benefits from this research accrue from the sharing of our data and results on public databases as described above.

### Author Contributions

**Alexander J. Bradshaw** contributed to the conceptualization of the project, specimen collection and curation, DNA extraction, data analysis, figure creation, and manuscript writing and editing. **Thomas Roehl** contributed to the conceptualization of the project, specimen collection and curation, DNA extraction, data analysis, figure creation, and manuscript writing and editing. **Sofie Irons** collected samples and performed data cleaning and character confirmation of iNaturalist observations. **Humza Musharraf** performed maintenance of cultures, performance of crossbreeding experiments, and data analysis related to hybrid vigor. **Isaac Perkis** collated data related to type specimens and their current voucher deposition, curation, and management of publicly available ITS sequences, and preparation of supplementary material. **Carlos Perez-Gazca** assisted in the management and extraction of DNA from all SSI and curation of data used for population structure assessment and crossbreeding assays. **Matthew W. Barrett** collected specimens of L. concinnus and **L**. *sajor-caju* in Australia, **Terry W. Henkel** and **Todd F. Elliott** collected *L. retinervis* and *Lentinus* sp. in Guyana, and **Nelson Menolli**, *Jr*. collected *P. tricholoma* in Brazil. **Mubashar Raza** conducted genome sequencing of *L. punjabensis*. **Javier F. Tabima** contributed to the conceptualization of the project, data analysis, funding, and manuscript writing and editing. **David S. Hibbett** contributed to the conceptualization of the project, specimen collection and curation, figure creation, funding, and manuscript writing and editing.

## Supporting Information

Additional supporting information is provided in the separate Supporting Information file:

Supplementary Methods S1–S9, Supplementary Results S1–S5, Supplementary Discussion S1–S3, Supplementary Figures S1–S5, and Supplementary Tables S1–S9.

