## Supplementary Information and Figures for "fSpecies delineation and cryptic diversity in the transatlantic mating compatible populations of the tiger sawgill mushroom, *Lentinus tigrinus*"

### Supplementary Methods

#### Methods S1. Specimen sources, collection, and culturing

Genomes and ITS barcode sequences were generated from 39 specimens, including 14 that were collected for this study and 25 that were received from fungaria (Supplementary Table 2). Ten specimens of *L. tigrinus* were collected at the Massachusetts Audubon Society Ipswich River Wildlife Sanctuary in Topsfield, Massachusetts, USA, where it grows primarily on logs and exposed roots and trunks of silver maple (*Acer saccharinum*) that are emergent from or immediately adjacent to the Ipswich River. Spore prints were taken and voucher specimens were air-dried at 95°F with a food dehydrator and stored in a herbarium cabinet. Two collections each of *L. retinervis* and an undescribed species of *Lentinus* sect. *Tigrini* (hereafter, *Lentinus* sp.) were made during low water conditions in the Ireng River, Guyana, from the aerially emergent portions of tropical hardwood logs otherwise submerged in the river channel.

Fungarium specimens emphasized *Lentinus* sect. *Tigrini.* Specimen metadata was accessed via MycoPortal (Miller & Bates, 2017) or directly through the holding institution's online collection database. Full specimen loans or sampled gifts were requested in compliance with the Nagoya protocol and the Convention on International Trade in Endangered Species of Wild Fauna and Flora (CITES) and were imported under APHIS permit (526-24-99-54054A1), when applicable. Index Herbariorum (Thiers, 2023) institution codes and collection numbers are reported in Supplementary Table 2. Geographic origins, year of collection, type status and all other pertinant voucher metadata of specimens are listed in Supplementary Table 2.

Tissue from fresh fruiting bodies were placed onto malt-yeast extract agar (MYA; 20 g agar, 20 g malt extract, 0.5 g yeast extract, 1 L reverse osmosis water) supplemented with 0.07 mg/mL benomyl, 0.025 mg/mL chloramphenicol, 0.6 µg/mL penicillin, 0.1 mg/mL streptomycin, and 0.01 mg/mL tetracycline. Cultures were stored on MYA slants at 4°C. To generate mycelium for gDNA extraction, the surface of a fully colonized plate was scraped with a plastic cell scraper which was then swirled into 50 mL malt yeast extract broth (20 g malt extract, 0.5 g yeast extract, 1 L reverse osmosis water) and left to grow at room temperature for one week or until the surface of the broth was fully colonized. Mycelium was harvested by vacuum filtration through a sterilized 2 µm pore size filter, placed into a plastic conical tube, freeze-dried overnight, and stored at -80°C.

Spores were collected in sterilized reverse osmosis water from spore prints or fresh hymenophore tissue and single spore isolates (SSIs) were produced by plating a dilution series (1:10, 1:100, 1:1000) of the spore suspension onto an MYA plate. Dried hymenophore tissue was also streaked directly onto MYA plates. After 2-4 days, plates were examined under a dissecting microscope and colonies that were visibly isolated from nearby growth were removed and subcultured to a new MYA plate for downstream experiments. Subcultured SSIs were confirmed to be monokaryotic by checking for the absence of clamp connections after two to five of vegetative growth.

#### Methods S2. DNA extraction, library preparation, and sequencing

DNA extraction and sequencing was performed following Bradshaw *et al.* (2024). 5 to 15 mg fragments of freeze-dried mycelium, when available, or hymenophore (spore-bearing tissue) tissue from dried fungarium and field samples were homogenized by placing them in 2.0 mL screw-cap tubes containing a single 3.0-mm and 8 × 1.5-mm stainless steel beads and shaking them at mid speed on a MINI-BEADEATER™ (Biospec Products). Mechanically homogenized samples were extracted overnight in a shaking incubator at 800 rpm and 56 °C in 500 µL of an SDS-based gDNA extraction buffer (0.1M NaCl, 0.01M TRIS HCl, pH 8, 0.25M EDTA, 1%SDS) with 10 µL Proteinase K (~20mg/ml). Overnight incubation was followed by a 2-hour incubation with 6ul of RNase A, after which total lysate was placed in phase-lock gel tubes made using Dow Corning™ High Vacuum Grease (ASIN:B001UHMNW0) along with an equal volume of Phenol:Chloroform:Isoamyl Alcohol (25:24:1, TE-saturated, pH 8.0) and mixed by gentle inversion for 15 min using a fixed speed tube rotator. After mixing, tubes were centrifuged at maximum speed (14,000×g) for 10 min. The aqueous layer was transferred to a new phase-lock gel tube and the process was repeated. DNA was precipitated from the aqueous phase by adding 5 M NaCl to a final concentration of 0.3 M and 2 volumes of room-temperature absolute ethanol, inverting the tubes 20× to thoroughly mix, followed by an overnight incubation at −20 °C. The next day, DNA was pelleted by centrifugation at 14,000×g for 10 minutes. The DNA pellet was washed twice with freshly prepared, ice-cold 70% ethanol, air-dried overnight at room temperature, and then resuspended in 150 µL of Monarch® DNA Elution Buffer (New England Biolabs [NEB], cat. no. T1016).

For older fungarium specimens, 75ul of the gDNA samples were cleaned and concentrated using the DNA Clean & Concentrator -5(®) kit (Zymo Research, cat. No. D4013) with 5x the DNA binding buffer to account for the short fragment typical of old fungarium vouchers. Fresh samples which did not exhibit high fragmentation were cleaned with the same kit, but utilizing only 2x the volume of DNA binding buffer, which preferentially selects samples above 2kb. Old fungarium Type specimen sequencing followed the same extraction method, but an altered library preparation in-house using the NEBNext UltraShear® FFPE DNA Library Prep Kit (NEB cat. no. E6655), while skipping the fragment shearing step, which allows for better sequencing of old fungaria material (Bradshaw, 2022; Varga *et al.*, 2025). Type specimens were sequenced at an increased depth of 6GB/per sample to account for lower library complexity and the presence of non-endogenous DNA. Less fragmented gDNAs were prepared with the NEBNext® Ultra™ II DNA Library Prep Kit for Illumina® (NEB cat. no. E7645) and sequenced to a depth of 1GB/sample. All libraries were sequenced on an Illumina® NovaSeq 6000 with PE 2 × 150 bp chemistry at Novogene corp., Sacramento CA.

#### Methods S3. Genome assembly, quality control, and type-specimen genomes

Raw sequencing read quality control was performed using FastQC v0.12.1 and MultiQC v1.14 (Ewels *et al.*, 2016) , followed by quality filtering and trimming with FASTP v0.23.4 (Chen *et al.*, 2018). After trimming, two assembly methods were performed. The first used the Metagenomic assembler MegaHit v1.2.9 (Li *et al.*, 2015) under default settings. The second was performed using SPAdes v3.15.2 (Bankevich *et al.*, 2012; Prjibelski *et al.*, 2020) with a custom kmer profile of 77, 85, 99, 111, and 127. Genome completeness was then measured and compared using Benchmarking Universal Single-Copy Orthologs (BUSCO) v6.0 (Simão *et al.*, 2015) with the AUGUSTUS (Stanke *et al.*, 2006) gene prediction pipeline using the “phanerochaete_chrysosporium” species training set and the polyporales_odb12 reference database. The assembly that produced the highest Complete BUSCO score for each sample was used for phylogenomic reconstruction. Assembly statistics were performed using QUAST v5.3.0 (Gurevich *et al.*, 2013-4-15). BUSCO scores and assembly statistics are reported in supplementary table 3. A deeper quality assessment of the hybrid assembly was performed using the comprehensive PAQman which indicated that 99.05% of the assembly exhibited normal coverage distribution, structural correctness metrics using CRAQ, which provides two measurements; R-AQI (read-based Assembly Quality Index) to quantify read support for accuracy and completeness, and S-AQI (structure-based Assembly Quality Index), which measures structural correctness by detecting potential misassembles (Li *et al.*, 2023).

Genomes from type specimens were assembled using SPAdes v3.15.2 with kmer lengths every 2 values between 21 and 127, inclusive, which is beneficial for assembling highly fragmented genomes (Bradshaw *et al.*, 2024). Before proceeding, the level of contaminating DNA sequences, a known issue in sequencing museum specimens (Skóra *et al.*, 2015), was qualitatively assessed. Following assembly, trimmed reads were aligned back to the de-novo genomes using bowtie 22.2.6 (Langmead & Salzberg, 2012), then indexed and sorted using samtools v1.9 (Danecek *et al.*, 2021). To assign taxonomy to contigs within each assembly, blastn 2.10.1 (Morgulis *et al.*, 2008) was used with an e-value of e-10 to create a hits file, which was then passed to BlobToolKit v4.4.5 (Challis *et al.*, 2020), which assigned total taxonomic ranks to each genome contig. Contigs were then filtered by the designations “Fungi” and “no-hit” and removal of reads below 5x coverage, with the --fastq flag to extract contamination-cleaned reads. Reassembly was then performed using SPades in the same manner as above. The ITS barcode loci were extracted using PathRacer (Shlemov & Korobeynikov, 2019) and Exonerate version 2.4.0 (Guy St.C., 2000) in conjunction with HMM profiles derived from previous studies (Bradshaw *et al.*, 2024).

#### Methods S4. Phylogenomic and ITS phylogenetic analyses

Phylogenomic analyses were performed using complete single-copy BUSCO genes extracted from each assembled genome using the polyporales_odb12 standard database (supplementary data). Multiple sequence alignment (MSA) of each BUSCO gene was performed using MAFFT v7.525 with the flags --maxiterate 1000 – localpair --reorder (Katoh, 2002-7-15). MSA’s were filtered using the “align filter” function of SEGUL 0.22.1 (Handika & Esselstyn, 2024). Filtering of BUSCO genes was performed using multiple minimal taxon percentage (--npercent) to attain matrix completion of each gene using an 85% complete threshold. Pre- and post-filtering statistics for the MSAs were performed using the “align summary” function of SEGUL (supplementary data). Concatenated and partitioned files were then generated using SEGUL “align concat” for downstream branch length estimation. Individual gene trees were created using IQ-TREE v3.0.1 (Wong *et al.*, 2025-4-7) using ModelFinder (-m MFP) (Kalyaanamoorthy *et al.*, 2017) and 1,000 ultrafast bootstrap (-bb 1000) replicates optimized using the --bnni flag (Hoang *et al.*, 2018). Gene trees were concatenated and used for summary coalescent analysis with the Accurate Species Tree EstimatoR (ASTER*) v1.19 (Zhang *et al.*, 2025), using the Weighted-hybrid algorithm. Branch lengths for summary coalescent species trees were estimated using IQ-TREE with the concatenated and partitioned file generated for the 85% filtered MSA.

The type specimens of *L. squamulosum* (K-M000984817)*, L. ravenelii* (K-M000955583)*, L. sajor-caju* (K-M000955945)*,* and *L. cladopus* (K-M000955886) yielded highly fragmented assemblies with low BUSCO scores (Supplementary Table 3), as such only ITS sequences were extracted from the assemblies for use in downstream phylogenetic analysis. To place them within the context our phylogenomic data, a phylogenetic analysis of ITS sequences from the lower quality type specimens and all the genome-sequenced materials was conducted. The phylogenomic tree, including predicted branch lengths, was use as a backbone monophyly constraint (Supplementary Figure 1) with IQ-Tree v3.0.1 and the same analytical method as above.

To expand geographic sampling of *L. tigrinus* and to place it in the context of the entire genus, a comprehensive data set of 681 ITS sequences of *Lentinus* was created (n = 636 from public, n=45 from this study). All GenBank records deposited under *Lentinus*, as well as common synonyms (e.g., *Panus tigrinus*), were initially included. Representatives of poroid species that have been transferred into *Lentinus* (*L. arcularius, L. brumalis, L. substrictus*) were also included, and five sequences of *P. tricholoma* were used for rooting purposes based on results of a previous phylogenetic analysis (Seelan *et al.*, 2015). ITS sequences were aligned and trimmed to the 5’ (GAT<-/CATTA) and 3’ (GACCT/->CAAA) conserved ITS pattern (Dentinger *et al.*, 2011-9-22). Sequences were removed if they were highly truncated (more than 100 bp from either conserved region), resulting in 487 (n= 442 from public, n=45 from this study) sequences for analysis. The filtered sequences were aligned using MAFFT v7.525 and their alignments were filtered with the smartgap function of clipkit v 2.6.1 (Steenwyk *et al.*, 2020-12-2). A maximum likelihood tree was constructed using IQ-TREE v2.4.0 (Minh *et al.*, 2020) in the same manner as above (Figure 3). The trimmed alignment comprised 487 sequences and 907 sites (375 parsimony-informative), and ModelFinder selected K2P+R3 under BIC. Inter- and intraspecific ITS sequence variation between “*Lentinus tigrinus*” Clade A and Clade B was estimated using the dist.dna function with the raw model implemented in ape v. 5.8-1 (Paradis & Schliep, 2019).

#### Methods S5. Hybrid reference assembly of Lenti7

We refined and improved the reference assembly of the publicly available genome Lenti7 (GCA_003813185.1). High molecular weight (HMW) gDNA for the Lenti7 strain was derived from freeze-dried cultures grown in 2% Malt Yeast Broth (MYB) liquid media and cleaned using the Zymo Clean and Concentrate Kit as described above. Size selection was performed using Blue Pippin. Library preparation and sequencing of HMW gDNA was done using the Oxford Naonopore MinION platform following the manufacturer's protocol, using the R10 FLO-MIN114 flow cell and SQK-LSK114 ligation chemistry kit. Raw pod5 files were base-called using Dorado version 1.0.2 (‘nanoporetech/dorado’, 2026) with the sup (super accurate) base-calling algorithm, then cleaned and trimmed using the custom fork of porechop (Wick, 2026) found at (https://github.com/mdondrup/Porechop/). Cleaned and quality-filtered long reads, along with Illumina reads, were used for hybrid assembly using MaSuRCA version v4.1.4 (Zimin *et al.*, 2017), with default settings. Finally, draft assemblies were processed using Redundans v2.0.1 (Pryszcz & Gabaldón, 2016) to remove duplicate and small (<200bp) contigs. Hybrid assemblies were assessed for further contamination using MegaBlast and BlobToolkit as above.

Quality assessment was performed using the PAQman v1.2.0 (O’Donnell *et al.*, 2025) pipeline, which leverages multiple commonly used, well-established bioinformatics tools to comprehensively assess genome assemblies. PAQman measures contiguity using QUAST (Gurevich *et al.*, 2013-4-15); generates BUSCO scores (Simão *et al.*, 2015); completeness and base-level error rates estimation by Merqury (Rhie *et al.*, 2020); structural correctness metrics using Classification of Regional Assembly Quality (CRAQ) (Li *et al.*, 2023); Coverage metrics generated through read mapping and utilities using Minimap2 (Li, 2018) for long and short read alignment, and Bedtools (Quinlan & Hall, 2010) for genomic coverage calculations. All Assembly stats can be found in Supplementary Table 4 and the full PAQman output is provided in supplementary data.

#### Methods S6. Variant calling and population structure

Genomic variants for the population dataset were derived from quality-processed short reads using the Genome Analysis Toolkit (GATK) v4.6.2.0 (Auwera & O’Connor, 2020). First, the hybrid reference genome of Lenti7 generated in this study was preprocessed using the faidx function of samtools v1.19 (Danecek *et al.*, 2021), the index function of bwa v0.7.17-r1188 (Li & Durbin, 2009), and a sequence dictionary created with the CreateSequenceDictionary function implemented by GATK v4.6.2.0. Genomic sequencing reads from both North American and Eurasian specimens were mapped against the reference using bwa, sorted with samtools, and duplicates marked using the MarkDuplicates function of GATK4. Haplotypes were called individually, and then joint genotyped using the HaplotypeCaller and JointGenotype functions of GATK4, respectively. Base Quality Score Recalibration (BQSR) was not used, as a known list of variants for *L. tigrinus* does not exist. The joint genotype VCF file was filtered using BCFtools v1.19 (Danecek *et al.*, 2021) to include only biallelic SNPs (-m2 -M2). Minor allele frequency (MAF) was calculated using the +fill-tags plugin, and low-frequency variants were removed (MAF $\leq 0.05$). Genotypes with read depth <10 were set to be missing, and loci with mapping quality <50 were excluded. Finally, the quality-filtered VCF file was then filtered to include only biallelic SNPS with no missing data, resulting in a high-confidence SNP dataset used for population genomic analyses.

Population structure was assessed using a maximum-likelihood clustering approach (ADMIXTURE) (Zhou *et al.*, 2011). Variant data were first converted from a filtered VCF to F binary format using PLINK v1.9 (Purcell *et al.*, 2007) with --double-id and --allow-extra-chr, producing BED, BIM, and FAM files. To indicate unique integer-coded marker identifiers required by ADMIXTURE, SNP IDs in the BIM file were replaced with sequential integers, and the corresponding BED and FAM files were retained unchanged. ADMIXTURE was run on the resulting dataset with cross-validation enabled (--cv) across $K=2–4$ ancestral populations. Model support was evaluated using cross-validation (CV) error, and the $K$ value with the lowest CV error was considered the best-supported clustering solution (in this dataset, *K*=2). For visualization, Q-matrix ancestry coefficients were imported into R, merged with sample metadata, and plotted using ggplot v4.0.1 (Wickham, 2016).

Population genetic analyses were performed in R using adegenet v2.1.11 (Jombart & Ahmed, 2011). Genetic diversity among predefined populations was quantified using adegenet as above; individuals were assigned to populations based on sampling locality, and pairwise FST values were computed with the function gl.fst.pop(), of the dartR v2.9.9.5 R package (Gruber *et al.*, 2018).

#### Methods S7. Gene prediction and functional annotation

To compare the gene content between intercontinental populations of *L. tigrinus*, functional annotation was performed using the Funannotate v1.8.17 fungal annotation pipeline (Palmer & Stajich, 2020). Before annotation, genomes were cleaned of adaptors and expected contamination using the Foreign Contamination Screen (FCS) (Astashyn *et al.*, 2024) tool to reduce the possibility of annotating genes from non-endogenous organisms. Decontaminated genomes where preprocessed using the “Funannotate clean” function removing contigs below 500bp and soft masking repetitive elements with TanTan (Frith, 2011). Preprocessed genomes were then used for gene prediction with a combination of Augustus (Stanke *et al.*, 2006), GenMark-ES (Borodovsky & Lomsadze, 2011), GlimmerHMM (Majoros *et al.*, 2004), and SNAP (Korf, 2004) gene prediction software with transcript evidence from the Expressed Sequence Tag (EST) evidence from the *L. tigrinus* (Lenti7) reference derived from MycoCosm (Grigoriev *et al.*, 2014) to guide gene prediction. It should be noted that both genomes, Lenti6 and Lenti7, of *L. tigrinus* derived from wu et al., 2018 are both of North American origin, thus they represent our proposed species *L. squamulosus* (Figure 1) rather than the Eurasian lineage of the iconotype of *L. tigrinus*. High-quality gene predictions were determined using EVidenceModeler (Haas *et al.*, 2008), with equal weight given to all gene prediction methods and repeat regions incorporated into the EVM step (--repeats2evm) to improve gene model placement in masked regions. Functional annotation of predicted gene models was performed using the Funannotate “annotate” function, with the basidiomycota_odb9 BUSCO database guiding quality evaluation. Functional Annotation was then performed with InterProScan5 5.59_91.0 (Jones *et al.*, 2014) and eggNOG-mapper v2.1.12 (Cantalapiedra *et al.*, 2021). Finally, secreted and transmembrane protein prediction was performed with Phobius v1.01 (Käll *et al.*, 2004) and the fast algorithm of SignalP 6 (Teufel *et al.*, 2022).

#### Methods S8. Fruiting, hybridization, and growth assays

To assess the veil development pattern exhibited by Eurasian *L. tigrinus*, two monokaryons from Hungary (NL.8115 and NL.8114, Supplementary Table 6) were mated and the resulting dikaryon was grown on approximately 150 ml of sterilized sawdust-bran medium (25 g hardwood sawdust, 5 g wheat bran, and 75 g water) in an 8 oz. glass mason jar with a 0.2 µm filter patch in the lid. After two weeks of incubation in darkness the lids were removed and the jars were transferred to a fruiting chamber with a 12h light/dark cycle, 93% humidity, and max 850 ppm $CO_2$. Mushrooms were observed over three days of development from primordium to maturity, after which they were dried and preserved. Additionally, the European lineage mushroom X_Rohr_NL.8114, the North American lineage mushroom GWAS, and the North American-European hybrid lineage mushroom TC_NL.8115 were observed during development and photographed at maturity (Supplementary Figure 4) (mushrooms produced for 2.13, below). Photographs of mature mushrooms were taken using a Canon Eos Rebel T7 with a Canon EF 100mm f/2.8L Macro IS USM lens.

To assess hybrid viability and fitness, monokaryotic isolates from five wild *L. tigrinus* mushrooms (F0) – from Hungary (NL.8114 and NL.8115), Germany (Rohr), and North America (FP.102501.T and SI.Lt.038) – were mated to produce four mushrooms (F1): 2 with only European parentage, 1 with only North American parentage, and 1 with hybrid (Europe and North American) parentage (Figure 7A, Supplementary Table 6). Mating was performed by placing a plug of agar from two monokaryotic strains on an MYA plate, letting the two strains interact, and removing a plug of agar from the interaction zone onto a fresh MYA plate to check for the presence of clamp connections (indicative of successful mating). Mushrooms were produced from the mated strains by inoculating and incubating each strain in the same manner as above. Mushrooms grew after 3-10 days, were harvested at maturity, and preserved by drying in a commercially available food dehydrator at the lowest heat setting.

Populations of monokaryotic progeny (F1 SSIs) were generated from our F1 sporocarps including six isolates each from the two European lineages, 12 isolates from the hybrid lineage, and 12 isolates from the North American lineage. Growth assays were conducted in five replicate trials (Supplementary Table 7). For each trial, each F1 SSI was grown on a 100 x 15 mm agar plate (MYA for trials 1-4, MEYA for trial 5) for 4 days. Each day, the diameter of the mycelium was measured at 4 distinct radii. The growth rate of the mycelium was then calculated by fitting the average daily radius to a linear model conducted in the base R statistical computing environment version 4.5.2. Overall growth rates were found to be multimodal using Hartigans' dip test (Hartigan & Hartigan, 1985-3-1), $D = 0.044805$, p-value = 0.00998) , but modality was not consistent between parental groups. Consequently, we compared mean growth rate between parental groups using an aligned rank transformed ANOVA with the model “rate ~ origin + (1|trial_number) + (1|ssi_code)” and conducted post-hoc contrast tests using the R package ARTool (Kay *et al.*, 2025). Additional Statistical tests including Shapiro-Wilk Test, Linear Mixed Effects Model (Bates *et al.*, 2015), ANOVA, Kruskal-Wallis Test and PermANOVA (Dixon, 2003) were also conducted with full results reported in Supplementary Table 8.

#### Methods S9. Parental genomic representation of the experimental hybrid

Illumina reads from the parental monokaryons, experimentally generated hybrid, and natural isolates (Supplementary Table 6) were mapped to the haploid *Lentinus* FP-102501-T_SSI-5-1 parental reference genome using BWA-MEM2. Variants were called with GATK HaplotypeCaller, specifying a ploidy of one for the parental monokaryons and two for dikaryotic samples. SNPs were restricted to biallelic sites and filtered using the criteria QD ≥ 2.0, QUAL ≥ 30, MQ ≥ 40, FS ≤ 60, and SOR ≤ 3. Parent-diagnostic SNPs were identified as sites at which FP-102501-T_SSI-5-1 carried the reference allele and NL-8115_SSI-15-1 carried the alternate allele, requiring a minimum parental depth of 10× and genotype quality of 30. Genotypes in downstream samples were considered callable (i.e., a specific position or region in the genome has a high enough sequencing quality and depth for a variant caller to accurately determine a sample's true genotype) at a minimum depth of 8× and genotype quality of 20.

Downstream analyses were performed in R using parent-diagnostic SNPs to quantify parental genomic representation in the experimental hybrid Hyb7. For each callable site, NL-parent allele fraction was calculated from reference and alternate allele depths, with values of 0 and 1 representing exclusive FP- and NL-parent support, respectively, and 0.5 representing equal parental support. Genome-wide parental representation, interclass heterozygosity, and genotype-based hybrid index were calculated across diagnostic loci. Regional variation was evaluated in non-overlapping 50-kb windows, retaining windows containing at least 10 callable diagnostic SNPs and ≥70% callability. Windows were summarized by hybrid index, interclass heterozygosity, and read-weighted parental allele fraction to identify localized departures from equal parental representation. Window- and genome-wide summaries are reported in Supplementary Table 9.

### Supplementary Results

#### Results S1. Genome sequencing and the Lenti7 hybrid assembly

Genomes were generated from 39 specimens (Supplementary Table 2). An average coverage of 63x, ranging from 25x to 199x achieved for non-fragmented libraries (n=35), and 190×, ranging from 159× to 215× for fragmented libraries (n=4) (see methods). BUSCO analysis yielded a range of 75% complete single copy orthologues (Lentinus_tigrinus_KM61383) to 98.6% (Lentinus_tigrinus_NL_8115), with an average complete score of 93.4% across the 41 genomes used for phylogenomic analysis (the four fragmented type-specimen assemblies had 29.0–58.1% complete BUSCOs). All quality control, sequencing, and assembly statistics are reported in Supplementary Table 3.

A Hybrid sequencing approached was used combining 24,529,104 raw short read Illumina sequences with 4,198,390 long-read oxford nanopore sequencing reads (read length n50=3,004) from the previously sequenced *“Lentinus tigrinus”* Lenti7 strain (Wu *et al.*, 2018). Our hybrid assembly was comprised of 74 scaffolds with and estimated size of 40,960,770bp, and a complete BUSCO score of 99.6% against the polyporales_odb12 database. The hybrid genome assembly of Lenti7 achieved a R-AQI score of 92.46 and S-AQI score of 88.91. All other assembly stats can be found in Supplementary Table 4.

#### Results S2. Placement of poroid taxa and outgroups

The poroid taxa, *L. brumalis, L. arcularius*, and *L. substrictus*, form a strongly supported clade that is the sister group of the lamellate species of *Lentinus sensu stricto*. However, the two *L. brumalis* genomes form a paraphyletic group within which the *L. arcularius* genome is nested (Figure 2). The outgroup *P. tricholoma* is divided into two strongly supported (LPP = 1.0) groups with two individuals each.

#### Results S3. Genus-wide ITS dataset and provenance of anomalous clade A records

A total of 636 sequences of *Lentinus*, including poroid species, were retrieved from NCBI GenBank. After filtering out misidentified and low quality sequences, the dataset included 442 sequences (69% of the total public dataset), with five sequences of *P. tricholoma* used as an outgroup. The phylogeny was divided into seventeen strongly supported (BS = 87-100%; avg. = 98%) clades, labeled A-Q in Figure 3 (which has collapsed clades outside of sect. *Tigrini*) and Supplementary Figure 2 (which is fully expanded). Twelve of the ITS-based clades are represented in the backbone-constrained ITS analysis (Figure 2). Forty-one ITS sequences were extracted from genomes, including those from the type specimens of *L. glabratus, L. punjabensis, L. retinervis,* and *Lentinus* sp. (Guyana). Four ITS sequences were derived from the type specimens of *L. squamulosum, L. ravenelii, L. sajor-caju,* and *L. cladopus*, for which there are no genome sequences.

*Lentinus tigrinus* was divided into two lineages, labeled clades A and B (BS = 100%). Pairwise comparisons between Clades A and B yielded a mean sequence divergence of 4.09% (range = 3.28–8.93%; n = 2,700 pairwise comparisons), indicating substantial genetic differentiation between the two lineages. Clade A contains 45 ITS sequences, including the types of *L. squamulosum* and *L. ravenelii*. Forty sequences are from the USA, one is from Russia (Zmitrovich & Kovalenko, 2016), and three are reported from the Philippines. The Russian specimen was collected on *Salix phylicifolia* in a floodplain near the Luga River, Leningrad Oblast, according to the herbarium label for the specimen (kindly provided by Ivan Zmitrovich). The ITS sequences from the Philippines are reported from collections in three widely separated provinces (Dolores, Quezon; Binanuaanan, Camarines Sur; Poblacion Alilem, Ilocos Sur) (Dulay *et al.*, 2022). A photograph of the specimen from Ilocos Sur resembles *L. squarrosulus* (Dulay *et al.*, 2022), as do other published images of “*L. tigrinus*” from the Philippines (Kalaw, 2021). One sequence in clade A was deposited as *L. villosus*, but that is an African species that resembles *L. crinitus* (sect. Rigidi); there is no information about the geographic origin of the sequence or existence of a voucher collection (Gerard Verkleij, pers. comm.). Clade B contains 60 sequences of *L. tigrinus* from Eurasia. The range of clade B extends from as far west as Portugal and England, and as far east as Mongolia and India, but it does not reach East Asia (based on available ITS squences).

#### Results S4. Other sections of Lentinus in the genus-wide ITS phylogeny

Sect. *Lentinus* was strongly supported (BS = 97%) as monophyletic (ignoring the type specimen of *L. glabratus*) and is composed of two groups, clade F (described above), and clade G, containing *L.*

*swartzii* (seven sequences; BS = 100%). Sect. *Lentodiellum* (clade H) included three sequences of *L. striatulus*, one sequence of *L. scleropus*, and two unidentified sequences, and was strongly supported as monophyletic (BS = 100%). Sect. Rigidi formed a paraphyletic assemblage of four clades (I-L), but the backbone nodes in that region of the phylogeny are moderately to weakly supported. Sequences identified as *L. squarrosulus* are distributed across clades I (92 sequences), J (13 sequences), and L (four sequences). Clades I-L each include sequences with two to four assigned names (most also contain unidentified sequences). The poroid species of *Lentinus* form a strongly supported (BS = 100%) monophyletic group of three clades (M-O) that correspond to *L. arcularius*, *L. substrictus*, and *L. brumalis* (respectively). The ITS sequence derived from the genome of “*Polyporus squamosus*” is identical to two sequences of *L. substrictus*. *Lentinus badius* (clade P) is the sole representative of sect. *Dicholamellatae* and is placed as the sister group of the poroid Lentini (clades M-O) with moderate (BS = 84%) support. The remaining lamellate *Lentini* (clades A-L) are weakly supported as monophyletic (BS = 72%).

##### Results S5. Functional gene content

Functional annotation identified substantial differences between North American and European populations of *L. tigrinus* (Figure 5). North American genomes contained more predicted protein-coding genes than European genomes (19,779 ± 851 versus 13,722 ± 864 genes) and consequently had higher absolute numbers of most annotated functional features. On average, North American genomes contained 534 CAZymes, 619 proteases, 1,022 secreted proteins, and 3,289 membrane proteins, compared with 439 CAZymes, 453 proteases, 912 secreted proteins, and 2,576 membrane proteins in European genomes. North American genomes also contained more Pfam and COG annotations overall (9,001 and 12,449 per genome, respectively) than European genomes (7,525 and 9,112).

#### Supplementary Discussion

##### Discussion S1. Misidentification and taxonomic problems across Lentinus

In his monograph of *Lentinus*, Pegler (1983) classified *L. tigrinus* in section Tigrini along with five other species, *L. concinnus* Pat., *L. glabratus* Mont., *L. lamelliporus* Har. & Pat., *L. retinervis* Pegler, and *L. sclerogenus* Sacc. Recently, a seventh species of sect. Tigrini, *L. punjabensis*, was described from southern Punjab, Pakistan (Asif *et al.*, 2024). According to Pegler (1983), *L. tigrinus* occurs primarily in Europe, Eurasia, and North America, although he also cited specimens from Africa, including Ghana, Nigeria, and Sudan (Supplementary Table 1). Many reports of *L. tigrinus* from tropical Asia, South America, Australasia, and Africa are likely to represent misidentifications of morphologically similar species, such as *L. crinitus* (Linn.: Fr.) Fr. and especially *L. squarrosulus* Mont. (Pegler, 1983).

The genus wide ITS analysis also highlights broader taxonomic problems within *Lentinus*. Sequences assigned to several morphologically defined species occur in multiple distantly related clades, and ten sequences deposited as *L. tigrinus* occur outside the two principal *L. tigrinus* lineages. Similar problems involve *L. concinnus*, *L. glabratus*, *L. crinitus*, *L. berteroi*, *L. squarrosulus*, and other taxa. Pegler noted that *L. tigrinus* is easily confused with other species of *Lentinus* inside and outside of sect. Tigrini, such as *L. concinnus*, *L. crinitus*, *L. sclerogenus*, and especially *L. squarrosulus*. His statement is borne out by our finding that there are four ITS sequences in clade D (containing *L. concinnus* and *L. punjabensis* of sect. Tigrini) and five sequences in clade I (containing *L. cladopus* and *L. squarrosulus* of sect. Rigidi) that were deposited in GenBank as “*L. tigrinus*” (Figure 3). Moreover, the type specimen of *L. glabratus*, which Pegler suggested is “closely related to the cosmopolitan species, *L. tigrinus*”, is nested in clade F, containing 53 sequences deposited as *L. crinitus* or *L. berteroi* of sect. Lentinus. Finally, the one sequence of “*L. tigrinus*” in clade O (*L. brumalis*) appears to be a misidentification, as *L. brumalis* has small angular pores, whereas *L. tigrinus* is lamellate. Some of these patterns undoubtedly represent misidentifications, which is a common occurrence in public datasets (Stavrou *et al.*, 2018; Bradshaw *et* *al.*, 2022) whereas others may reflect unrecognized species diversity or taxonomic concepts requiring revision. Another misidentification revealed by our analyses is that of the genome of “*Polyporus squamosus*” (Hage et al., 2021), which has an extracted ITS sequence that strongly suggest that it is a *L. substrictus*, which was formerly classified as *Polyporus ciliatus*. *Polyporus squamosus* is a distantly related member of the Polyporaceae (Justo et al., 2017; Xu et al., 2025). All in all, morphology-based species identification in Lentinus and related polypores appears to be challenging, even for experts, further emphasizing the importance of connecting molecular lineages to type material rather than relying exclusively on names assigned to contemporary sequence records.

#### Discussion S2. Constraining ITS analyses with a phylogenomic backbone

Complimentary to our phylogenomic dataset, placing publicly available molecular data within the context of a phylogenomic backbone allowed us to evaluate both a more speciose, but also geographically diverse dataset. Although ITS provides less resolution of deeper relationships within *Lentinus* than a fully phylogenomic dataset, constraining its topology with genomic dataset allows for a more robust confirmation of deeper splits along with the benefit of a broader geographic sampling offered by ITS data.

#### Discussion S3. Hybrid performance relative to parental growth

This comparison is important because it separates reduced hybrid performance from a simple difference in growth rate between North American and Eurasian populations. If one parental lineage were intrinsically slow-growing, reduced growth among intercontinental progeny could potentially result from inheritance of alleles associated with that parental phenotype. Instead, the similar performance of the parental groups, coupled with reduced performance following their combination, is consistent with reduced fitness emerging from interactions between divergent genomic backgrounds.

### Supplementary Figures

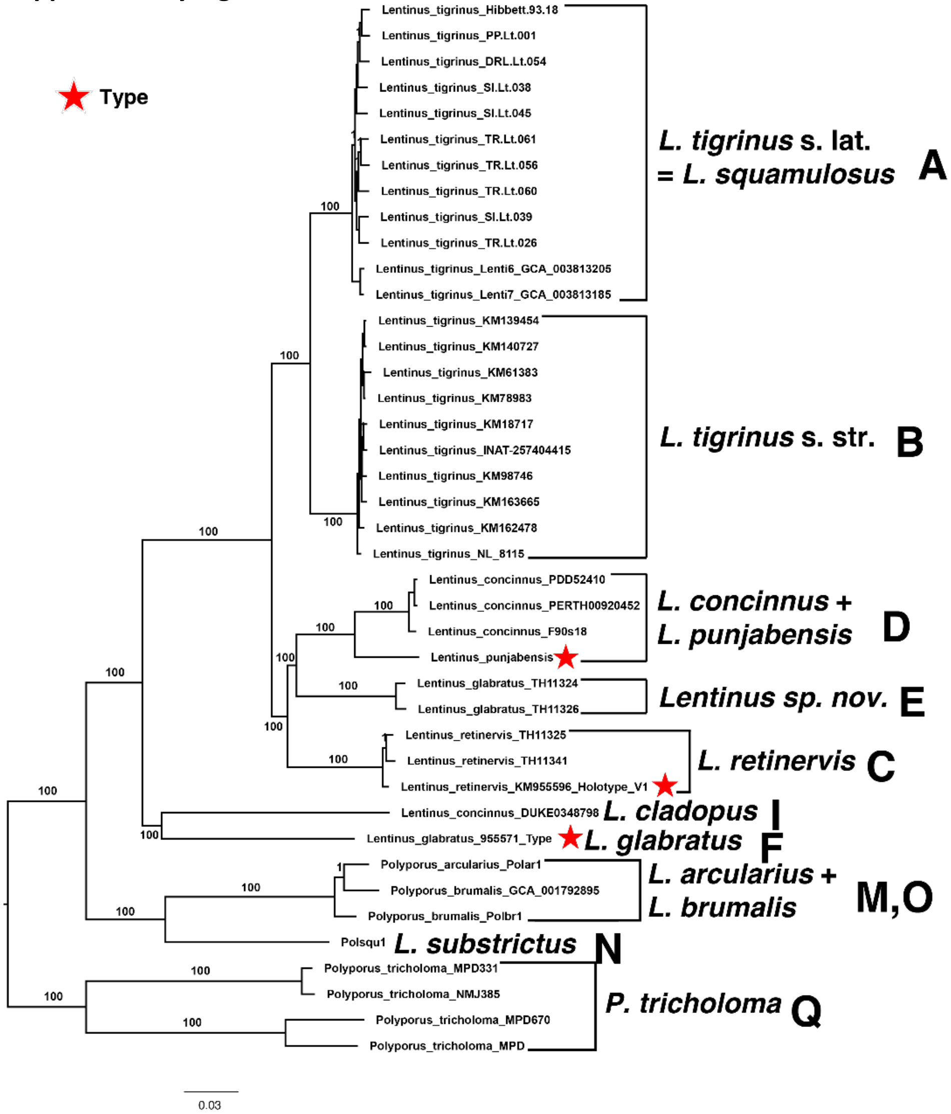


**Supplementary Figure 1: Phylogenomic constraint tree**

Species tree of 41 genomes of *Lentinus* and *Polyporus* inferred with ASTER (weighted-hybrid algorithm) from individual gene trees of single-copy BUSCO genes (polyporales_odb12; 85% matrix-completeness filter). Branch lengths were estimated with IQ-TREE from the concatenated, partitioned alignment. This topology, including branch lengths, was used as the backbone constraint for the ITS analysis that places type specimens lacking high-quality assemblies (Figure 2). Clade letters correspond to the ITS clades in Figure 3 and Supplementary Figure 2. Red stars indicate type specimens. Values at nodes are ASTER local posterior probabilities. The tree is rooted with *Polyporus tricholoma*.

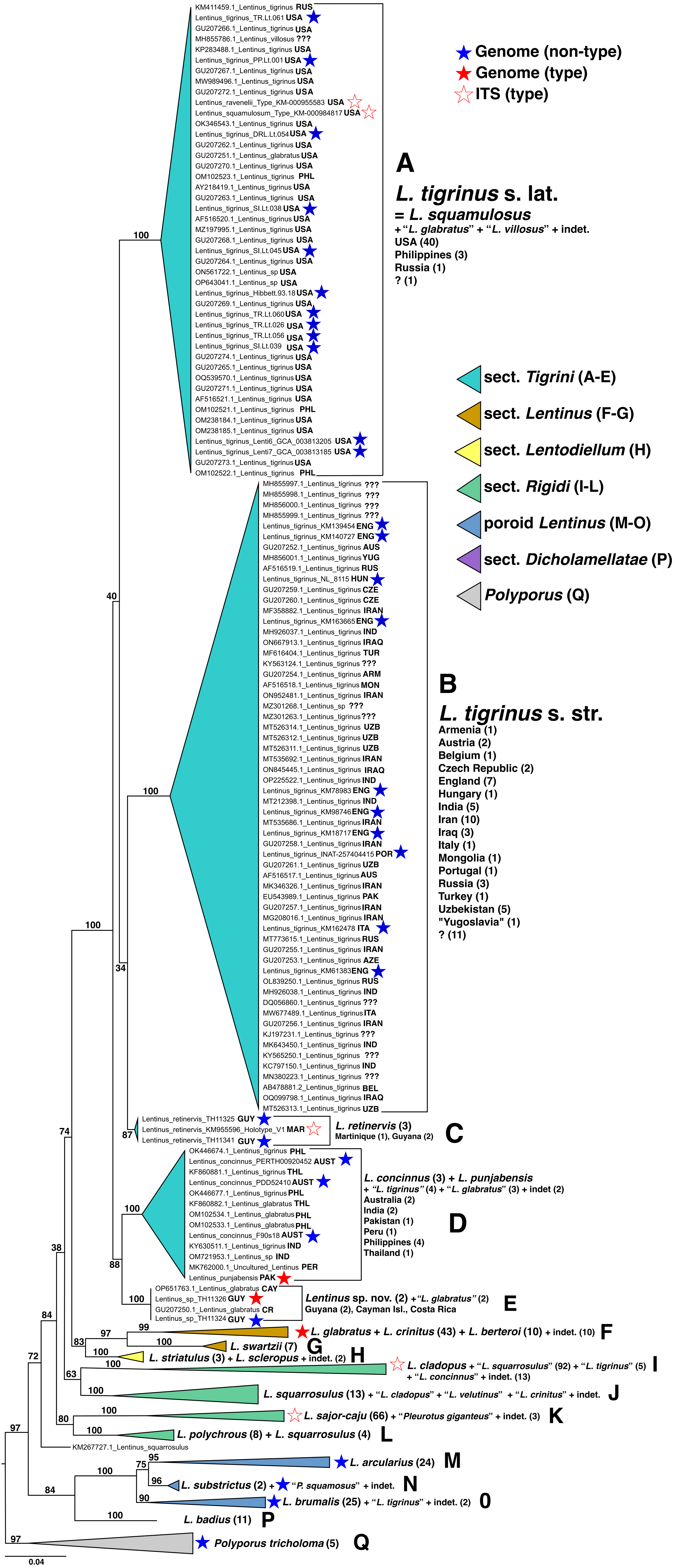

Genome (non-type)
Genome (type)
ITS (type)
sect. Tigrini (A-E)
sect. Lentinus (F-G)
sect. Lentodiellum (H)
sect. Rigidi (I-L)
poroid Lentinus (M-O)
sect. Dicholamellatae (P)
Polyporus (Q)
KM411459.1_Lentinus_tigrinus RUS
Lentinus_tigrinus_TR.Lt.061 USA
GU207266.1_Lentinus_tigrinus USA
MH855786.1_Lentinus_villosus ???
KP283488.1_Lentinus_tigrinus USA
Lentinus_tigrinus_PP.Lt.001 USA
GU207267.1_Lentinus_tigrinus USA
MW989496.1_Lentinus_tigrinus USA
GU207272.1_Lentinus_tigrinus USA
Lentinus_ravenelii_Type_KM-000955583 USA
Lentinus_squamulosum_Type_KM-000984817 USA
OK346543.1_Lentinus_tigrinus USA
Lentinus_tigrinus_DRL.Lt.054 USA
GU207262.1_Lentinus_tigrinus USA
GU207251.1_Lentinus_glabratus USA
GU207270.1_Lentinus_tigrinus USA
OM102523.1_Lentinus_tigrinus PHL
AY218419.1_Lentinus_tigrinus USA
GU207263.1_Lentinus_tigrinus USA
Lentinus_tigrinus_SI.Lt.038 USA
AF516520.1_Lentinus_tigrinus USA
MZ197995.1_Lentinus_tigrinus USA
GU207268.1_Lentinus_tigrinus USA
Lentinus_tigrinus_SI.Lt.045 USA
GU207264.1_Lentinus_tigrinus USA
ON561722.1_Lentinus_sp USA
OP643041.1_Lentinus_sp USA
Lentinus_tigrinus_Hibbett.93.18 USA
GU207269.1_Lentinus_tigrinus USA
Lentinus_tigrinus_TR.Lt.060 USA
Lentinus_tigrinus_TR.Lt.026 USA
Lentinus_tigrinus_TR.Lt.056 USA
Lentinus_tigrinus_SI.Lt.039 USA
GU207274.1_Lentinus_tigrinus USA
GU207265.1_Lentinus_tigrinus USA
OQ539570.1_Lentinus_tigrinus USA
GU207271.1_Lentinus_tigrinus USA
AF516521.1_Lentinus_tigrinus USA
OM102521.1_Lentinus_tigrinus PHL
OM238184.1_Lentinus_tigrinus USA
OM238185.1_Lentinus_tigrinus USA
Lentinus_tigrinus_Lenti6_GCA_003813205 USA
Lentinus_tigrinus_Lenti7_GCA_003813185 USA
GU207273.1_Lentinus_tigrinus USA
OM102522.1_Lentinus_tigrinus PHL
A
L. tigrinus s. lat.
= L. squamulosus
+ “L. glabratus” + “L. villosus” + indet.
USA (40)
Philippines (3)
Russia (1)
? (1)
MH855997.1_Lentinus_tigrinus ???
MH855998.1_Lentinus_tigrinus ???
MH856000.1_Lentinus_tigrinus ???
MH855999.1_Lentinus_tigrinus ???
Lentinus_tigrinus_KM139454 ENG
Lentinus_tigrinus_KM140727 ENG
GU207252.1_Lentinus_tigrinus AUS
MH856001.1_Lentinus_tigrinus YUG
AF516519.1_Lentinus_tigrinus RUS
Lentinus_tigrinus_NL_8115 HUN
GU207259.1_Lentinus_tigrinus CZE
GU207260.1_Lentinus_tigrinus CZE
MF358882.1_Lentinus_tigrinus IRAN
Lentinus_tigrinus_KM163665 ENG
MH926037.1_Lentinus_tigrinus IND
ON667913.1_Lentinus_tigrinus IRAQ
MF616404.1_Lentinus_tigrinus TUR
KY563124.1_Lentinus_tigrinus ???
GU207254.1_Lentinus_tigrinus ARM
AF516518.1_Lentinus_tigrinus MON
ON952481.1_Lentinus_tigrinus IRAN
MZ301268.1_Lentinus_sp ???
MZ301263.1_Lentinus_tigrinus ???
MT526314.1_Lentinus_tigrinus UZB
MT526312.1_Lentinus_tigrinus UZB
MT526311.1_Lentinus_tigrinus UZB
MT535692.1_Lentinus_tigrinus IRAN
ON845445.1_Lentinus_tigrinus IRAQ
OP225522.1_Lentinus_tigrinus IND
Lentinus_tigrinus_KM78983 ENG
MT212398.1_Lentinus_tigrinus IND
Lentinus_tigrinus_KM98746 ENG
MT535686.1_Lentinus_tigrinus IRAN
Lentinus_tigrinus_KM18717 ENG
GU207258.1_Lentinus_tigrinus IRAN
Lentinus_tigrinus_INAT-257404415 POR
GU207261.1_Lentinus_tigrinus UZB
AF516517.1_Lentinus_tigrinus AUS
MK346326.1_Lentinus_tigrinus IRAN
EU543989.1_Lentinus_tigrinus PAK
GU207257.1_Lentinus_tigrinus IRAN
MG208016.1_Lentinus_tigrinus IRAN
Lentinus_tigrinus_KM162478 ITA
MT773615.1_Lentinus_tigrinus RUS
GU207255.1_Lentinus_tigrinus IRAN
GU207253.1_Lentinus_tigrinus AZE
Lentinus_tigrinus_KM61383 ENG
OL839250.1_Lentinus_tigrinus RUS
MH926038.1_Lentinus_tigrinus IND
DQ056860.1_Lentinus_tigrinus ???
MW677489.1_Lentinus_tigrinus ITA
GU207256.1_Lentinus_tigrinus IRAN
KJ197231.1_Lentinus_tigrinus ???
MK643450.1_Lentinus_tigrinus IND
KY565250.1_Lentinus_tigrinus ???
KC797150.1_Lentinus_tigrinus IND
MN380223.1_Lentinus_tigrinus ???
AB478881.2_Lentinus_tigrinus BEL
OQ099798.1_Lentinus_tigrinus IRAQ
MT526313.1_Lentinus_tigrinus UZB
B
L. tigrinus s. str.
Armenia (1)
Austria (2)
Belgium (1)
Czech Republic (2)
England (7)
Hungary (1)
India (5)
Iran (10)
Iraq (3)
Italy (1)
Mongolia (1)
Portugal (1)
Russia (3)
Turkey (1)
Uzbekistan (5)
"Yugoslavia" (1)
? (11)
Lentinus_retinervis_TH11325 GUY
Lentinus_retinervis_KM955596_Holotype_V1 MAR
Lentinus_retinervis_TH11341 GUY
L. retinervis (3)
Martinique (1), Guyana (2)
C
OK446674.1_Lentinus_tigrinus PHL
Lentinus_concinnus_PERTH00920452 AUST
KF860881.1_Lentinus_tigrinus THL
Lentinus_concinnus_PDD52410 AUST
OK446677.1_Lentinus_tigrinus PHL
KF860882.1_Lentinus_glabratus THL
OM102534.1_Lentinus_glabratus PHL
OM102533.1_Lentinus_glabratus PHL
Lentinus_concinnus_F90s18 AUST
KY630511.1_Lentinus_tigrinus IND
OM721953.1_Lentinus_sp IND
MK762000.1_Uncultured_Lentinus PER
Lentinus_punjabensis PAK
L. concinnus (3) + L. punjabensis
+ “L. tigrinus” (4) + “L. glabratus” (3) + indet (2)
Australia (2)
India (2)
Pakistan (1)
Peru (1)
Philippines (4)
Thailand (1)
D
OP651763.1_Lentinus_glabratus CAY
Lentinus_sp_TH11326 GUY
GU207250.1_Lentinus_glabratus CR
Lentinus_sp_TH11324 GUY
Lentinus sp. nov. (2) + “L. glabratus” (2)
Guyana (2), Cayman Isl., Costa Rica
E
L. glabratus + L. crinitus (43) + L. berteroi (10) + indet. (10) F
L. swartzii (7) G
L. striatulus (3) + L. scleropus + indet. (2) H
L. cladopus + “L. squarrosulus” (92) + “L. tigrinus” (5) + “L. concinnus” + indet. (13) I
L. squarrosulus (13) + “L. cladopus” + “L. velutinus” + “L. crinitus” + indet. J
L. sajor-caju (66) + “Pleurotus giganteus” + indet. (3) K
L. polychrous (8) + L. squarrosulus (4) L
KM267727.1_Lentinus_squarrosulus
L. arcularius (24) M
L. substrictus (2) + “P. squamosus” + indet. N
L. brumalis (25) + “L. tigrinus” + indet. (2) 0
L. badius (11) P
Polyporus tricholoma (5) Q
100
40
100
34
100
87
74
100
88
100
38
84
83
97
99
100
100
72
63
100
100
80
100
100
97
84
100
75
95
96
90
100
97
0.04

**Supplementary Figure 2: Fully expanded ITS tree**
Maximum-likelihood phylogeny of 487 ITS sequences of *Lentinus* (442 from GenBank and 45 from this study), inferred with IQ-TREE v2.4.0 (Minh et al., 2020; K2P+R3 model; 907 aligned sites) from a MAFFT alignment trimmed with ClipKIT and rooted with five sequences of *Polyporus tricholoma*. This is the fully expanded version of Figure 3. Clades A–Q correspond to those discussed in the text. Ultrafast bootstrap values (1,000 replicates) are shown adjacent to branches. Blue stars indicate ITS sequences extracted from genomes of non-type specimens; red stars indicate ITS sequences extracted from genomes of type specimens; red-outlined stars indicate ITS sequences obtained from type specimens without complete genomes

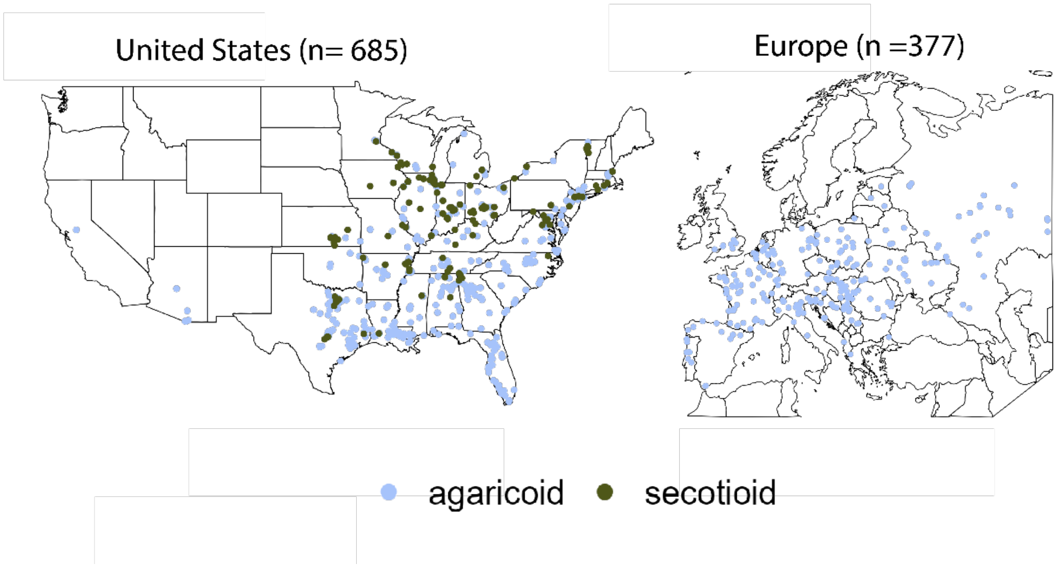


**Supplementary Figure 3: iNaturalist observations of *Lentinus tigrinus* from North America and Europe**
(Left) All geocoordinate points found across the United States (n=685) observed between 2008 and 2023, (Right) All geocoordinate points found across the Europe observed between 2025 and 2026. Morphological phenotype is represented by color with agaricoid in light blue and secotioid in sage.

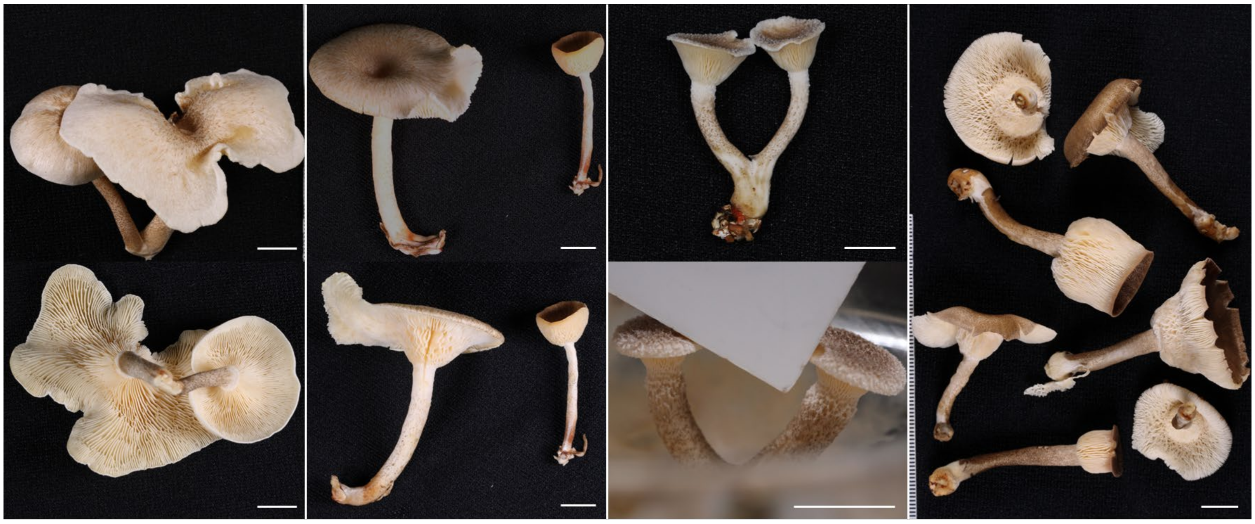

European Lineage
X_NL.8115_SSI.15_NL.8114_SSI.4

European Lineage
X_Rohr_SSI.8.A_NL.8114_SSI.4

Hybrid Lineage
TC_NL.8115_SSI.15

North American Lineage
GWAS

**Supplementary Figure 4: Morphology comparison of F1 progeny from European, Hybrid, and North American Lineages.**
(Left) European lineages expressing an agaricoid phenotype with a partial veil, (center) The hybrid lineage expressing an agaricoid phenotype with a partial veil that does not fully close during development, white paper used to support the sporophores to image gill structure. (Right) North American lineage with an agaricoid phenotype which lacked a partial veil at all stages of development. The White scale bar in all images = 1 cm.

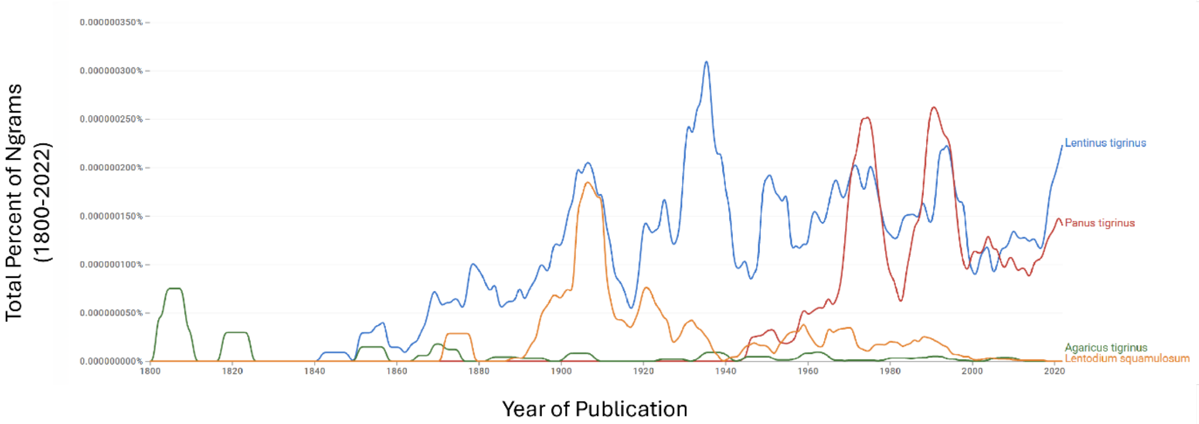


**Supplementary Figure 5: nGram analysis of commonly used synonyms of *Lentinus tigrinus*.**
Relative frequency of the terms "*Lentinus tigrinus*", "*Panus tigrinus*", "*Agaricus tigrinus*" and "*Lentodium squamulosum*" in the Google Books corpus from 1800 to 2022, expressed as a percentage of all n-grams of the same length, from the Google Books Ngram Viewer (Michel et al., 2011) with a smoothing value of 3. The terms "*Lentinus squamulosus*", "*Lentinus ravenelii*" and "*Lentinus schweinitzii*" were also searched but returned no results.

#### Supplementary Tables

Supplementary Tables S1–S9 are provided as a separate spreadsheet file.
**Supplementary Table 1:** Specimens cited by Pegler (1983)
**Supplementary Table 2:** Voucher and Specimen Information Table
**Supplementary Table 3:** Genome assembly statistics
**Supplementary Table 4:** Lenti7 hybrid assembly statistics
**Supplementary Table 5:** iNaturalist and fungarium veil assessment
**Supplementary Table 6:** Morphology and hybridization strains
**Supplementary Table 7:** Hybrid growth rates, with F1 single-spore isolate parentage key
**Supplementary Table 8:** Hybrid vigor statistics
**Supplementary Table 9:** Genome Wide parental bias
